# Pedagogical knowledge about how people learn predicts student learning gains in introductory biology, and active learning does not

**DOI:** 10.64898/2026.12.29.777164

**Authors:** Tessa C. Andrews, Cristine Donham, Matthew J. Madison, Benjamin D. Jackson, Alexandra C. Cooper, Alex H. Waugh

**Author notes:** Corresponding author: Tessa Andrews 120 East Green St., Athens, GA, 30602.

## Abstract

Active learning effectiveness varies and one possible explanation is that teaching knowledge influences how instructors enact these practices. This large-scale study investigated which types of teaching knowledge predicted student learning in introductory biology courses around the United States. We tested hypotheses about the impact of pedagogical knowledge, which is generalizable across topics, and topic-specific pedagogical content knowledge. We also tested how instructional strategies mediated relationships between teaching knowledge and student learning, and followed up, asking whether active learning predicted student learning. We used interviews to elicit teaching knowledge, and appraised knowledge with qualitative and quantitative approaches. We measured student learning using a pre/post-test design with research-based concept inventories. Lastly, we undertook theoretically grounded analysis of active learning in recorded lessons. We used hierarchical linear models to examine relationships between teaching knowledge, instructional practices, and student learning. One type of knowledge, pedagogical knowledge about how people learn, predicted student learning gains. Students learned more when their instructors thought students learned from generating something beyond what had been presented to them. This knowledge also predicted use of active learning, though this did not explain its relationship with learning. Learning gains were modest across courses and active learning did not predict student learning.

## INTRODUCTION

The most robust evidence of the effectiveness of active learning teaches us that active learning can be better than lecture but offers little specific guidance to instructors about which practices to use or how (e.g., Freeman et al., 2014; Deslauriers et al., 2019; Theobald et al., 2020). As a result, college instructors are left to interpret, adapt, and enact active learning in their classrooms with little or no direction. This creates a central role for teaching knowledge in effective instruction.

Instructors rely on teaching knowledge to make countless decisions involved in planning and teaching each class period (e.g., Gess-Newsome et al., 2003; van Driel et al., 2023). This knowledge informs the selection and sequencing of learning objectives, learning opportunities created, assessment of learning, the classroom environment cultivated, and real-time decision-making during class (e.g., Andrews et al., 2019; Waugh et al., 2025). Teaching knowledge influences not just what instructors do in the class, but how they do it. College instructors vary substantially in how they enact evidence-based instructional practices (Henderson & Dancy, 2009; Vickrey et al., 2015; Dancy et al., 2016), which influences students’ learning opportunities (Stains & Vickrey, 2017). Even for well-defined practices like Peer Instruction (Mazur, 1997), only about half of the instructors who use it enact it as intended (Turpen & Finkelstein, 2009; Dancy et al., 2016), and some of the most common deviations may undermine the strategy’s benefits for students (Dancy et al., 2016; Stains & Vickrey, 2017). Despite the potentially crucial role of teaching knowledge in a wide range of important instructional decisions, it has received sparse scholarly attention in undergraduate STEM education contexts (Andrews et al., 2022). This study builds on prior qualitative work about the role of teaching knowledge in active-learning instruction by characterizing the knowledge used by introductory biology faculty in a large national sample and examining how teaching knowledge relates to student learning gains and instructional practices.

### The Impact of Teaching Knowledge

Researchers who study K12 education long ago recognized the centrality of teaching expertise to student success and set about systematically studying the expertise teachers needed to be effective (van Driel et al., 2023). Unsurprisingly, disciplinary content knowledge is indispensable for effective teaching (e.g., Ball et al., 2008; Kanter and Konstantopoulos, 2010; Baumert et al., 2010; Roth et al., 2011; van Driel et al., 2023), including disciplinary facts and concepts, organizing principles and structures of the discipline, disciplinary competencies, as well as awareness of how knowledge is built and refined in the discipline (e.g., Ball et al., 2008). However, disciplinary content knowledge is best considered necessary but insufficient for effective teaching (Baumert et al., 2010).

This study examines teaching knowledge beyond disciplinary content knowledge and how it relates to student learning, a relationship that must be mediated by instructional practices (Figure 1). The conceptual framework that guided this work is informed by evidence-based theoretical frameworks of teaching knowledge, as elaborated in subsequent sections (e.g., Auerbach & Andrews, 2018, Gess-Newsome, 2015; Chan & Hume, 2019; Andrews et al., 2022).

**Figure 1.**
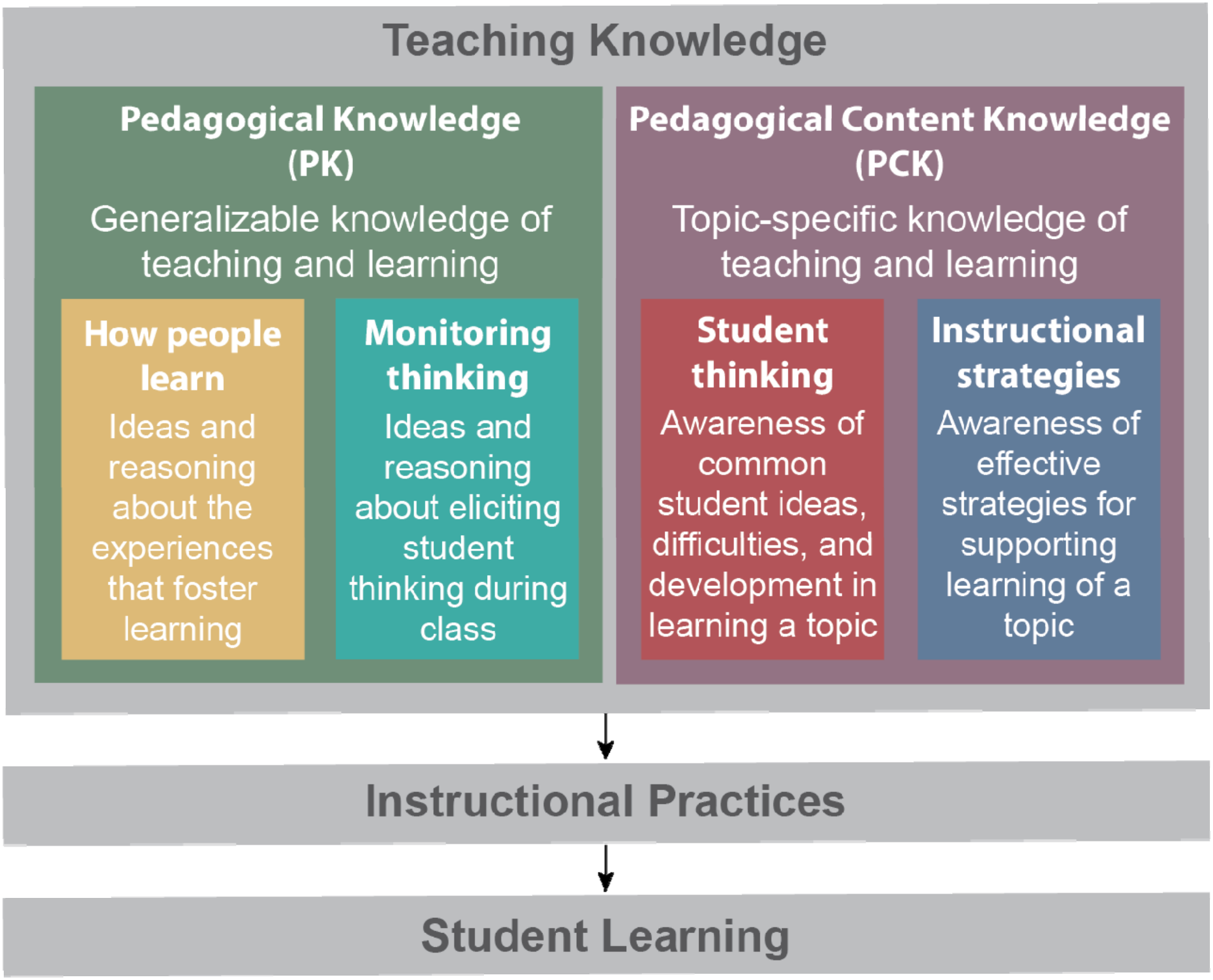
Conceptual framework guiding this study. Teaching knowledge, including generalizable pedagogical knowledge and topic-specific pedagogical content knowledge, impact instructional practices, which impact student learning. This study examined four types of teaching knowledge, defined briefly based on prior theory and empirical work.

#### Pedagogical Knowledge (PK) is Generalizable Across Topics

Teaching requires pedagogical knowledge, which is knowledge of teaching and learning that is generalizable across topics. Pedagogical knowledge includes ideas about why and how to create effective learning opportunities, monitor and respond to student thinking, motivate students, create equitable learning opportunities, promote metacognition, and manage classroom logistics (Morine-Dershimer & Kent, 1999; König et al., 2014; Auerbach & Andrews, 2018; Waugh et al., 2026). In analyzing others’ teaching, expert active-learning biology instructors used more pedagogical knowledge than novices about how people learn, how to monitor student thinking, and how to hold students accountable (Auerbach & Andrews, 2018). Pedagogical knowledge may be especially relevant in active-learning classrooms, where instructors’ roles are more varied and complex than preparing and delivering lectures. Yet college instructors do not necessarily gain pedagogical knowledge through teaching experience alone (Waugh et al., 2026), and the relationship between this knowledge and student learning gains has yet to be examined.

**Pedagogical knowledge about how people learn** includes instructors’ ideas about how people learn and how instructors foster learning. College instructors rely on a range of ideas about learning, and these ideas can explain variation in how they teach (e.g., Borrego et al., 2013^1^; Hora, 2014^1^; Gibbons et al., 2018^1^; Popova et al., 2020^1^; Idsardi et al., 2023^1^; Waugh et al., 2026). College STEM instructors draw on pedagogical ideas such as: students learn from chances to practice and apply their knowledge; students learn from opportunities to explain their ideas to others; or students learn by listening to the instructor, with active learning providing breaks from lecture time (e.g., Borrego et al., 2013; Hora, 2014; Popova et al., 2020; Andrews et al., 2019; Waugh et al., 2026). These ideas about how people learn can influence the in-class tasks that instructors design, the guidance they provide to students about how to engage in those tasks, and the way they elicit and respond to student reasoning during class (e.g., Andrews et al., 2019; Waugh et al., 2026). However, instructors’ ideas about how people learn may not always be applied in practice, potentially due to instructional context or the salience of other ideas and priorities (e.g., Popova et al., 2020; Idsardi et al., 2023; Waugh et al., 2026).

Active-learning instructors also use **pedagogical knowledge about monitoring thinking** to inform how and why they elicit students’ biological ideas (Auerbach & Andrews, 2018). This knowledge may be especially important in active learning settings because strategies like clicker questions and small-group discussion provide instructors with more opportunities to hear students’ ideas compared to lecture-dominated courses. Differences in how instructors regard the instructional utility of student thinking correspond to variation in how they choose to access, interpret, and respond to student thinking in active-learning courses (Gehrtz et al., 2022; Gehrtz et al., 2024). Sometimes instructors rely on the idea that student thinking is central to their teaching and therefore spend considerable time interacting with students during small-group discussions and make decisions and their next instructional move based on what they learn about students’ thinking. Other times instructors view student thinking as providing a quick gauge of the accuracy of student thinking and therefore seek out less extensive and detailed information about student thinking (Auerbach & Andrews, 2018; van Es & Sherin, 2021; Gehrtz et al., 2022; Gehrtz et al., 2024).

The construct of pedagogical knowledge may overlap with how some scholars describe teaching beliefs, but the field lacks evidence that beliefs and knowledge are distinguishable cognitive constructs (see more discussion in Waugh et al., 2026). Contemporary theory recognizes pedagogical knowledge as a distinct teacher professional knowledge base and positions beliefs as amplifiers and filters between knowledge and practice, but it is not clear how to empirically distinguish between cognitions that influence practice directly and cognitions that filter other ideas that influence practice (Gess-Newsome, 2015; Carlson et al. 2019). Given this lack of conceptual and theoretical clarity, we interpret all pedagogical ideas uttered by participants in this study as teaching knowledge. We view teachers as life-long learners in their teaching and contend that framing the pedagogical ideas linked closely to their practice as “knowledge” recognizes the intellectual work of teaching and implies that their expertise can be developed over time.

#### Pedagogical Content Knowledge (PCK) is Topic-Specific

Another critical body of teaching knowledge is pedagogical content knowledge (PCK), which is topic-specific knowledge about teaching and learning (e.g., Abell, 2008; Gess-Newsome, 2015; Chan & Hume, 2019). PCK depends on disciplinary content knowledge but extends well beyond the expertise needed by a practitioner in the discipline (e.g., a biologist) (Ball et al., 2008). This knowledge is specialized to the work of teaching, enabling instructors to create effective opportunities for students to build their knowledge about disciplinary topics. Instructors have distinct PCK for each topic they teach (e.g., natural selection, Mendelian inheritance, central dogma), including knowledge about what makes learning a specific topic challenging and the most useful strategies for helping students develop productive ways of thinking about a topic (Shulman, 1986). Instructor’s PCK can influence instructional decisions (e.g., Park *et al*. 2011, Santagata & Yeh 2014; Copur-Gencturk et al., 2025) and student learning in K12 settings (Baumert et al., 2010; Sadler et al., 2013; Keller et al., 2017; Chan et al., 2026^2^).

Researchers across STEM disciplines consistently focus on two components of PCK: (i) knowledge of student thinking about a topic; and (ii) knowledge of instructional strategies for teaching a topic, because these components are closely linked to classroom practice (e.g., Park & Chen, 2012; Chan & Hume, 2019). **PCK about student thinking** includes awareness of ideas students often use about a topic, what makes a topic difficult to learn (or not), and how student thinking can be expected to change with instruction (e.g., Magnusson et al., 1999; Park & Oliver, 2008). **PCK about instructional strategies** includes awareness of effective approaches for supporting students in reconstructing their ideas about a topic, including activities, representations, analogies, examples, etc. (e.g., Magnusson et al., 1999; Park & Oliver, 2008). Current theory also defines two additional components of PCK that we did not separately examine in this study, topic-specific knowledge of curriculum and assessment (Chan & Hume, 2019).

PCK informs the planning and implementation of active-learning lessons (Andrews et al., 2022). Instructors capitalize on their PCK to anticipate the ideas students will have about a topic and to design in-class tasks to target what they know is most difficult about a topic (e.g., Andrews et al., 2019; Gehrtz et al., 2022; Waugh et al., 2025). Without this knowledge, instructors have trouble predicting how easy or difficult in-class tasks will be for students, how tasks will cue students’ ideas, and the strategies students will use to solve problems (Wagner et al., 2007; Johnson & Larsen, 2012; Waugh et al., 2025). In class, PCK equips instructors to efficiently interpret the ideas that students share and helps them pursue productive student ideas in ongoing discussion. Without adequate PCK, instructors struggle to make sense of students’ partially formed ideas quickly enough to appropriately respond to and use them during in-class discussions (Wagner et al., 2007; Speer & Wagner, 2009; Johnson & Larsen, 2012).

Instructors do not efficiently build PCK through teaching experience alone (e.g., Chan & Yung, 2018; Waugh et al., 2025). PCK development accelerates through intentional efforts to surface, make sense of, and use students’ ideas (e.g., Chan & Yung, 2015; Gehrtz et al., 2022; Waugh et al., 2025) and professional development designed to cultivate these experiences can increase teachers’ PCK (e.g., Wilson et al., 2018).

#### Domains of Teaching Knowledge Are Interconnected

These bodies of teaching knowledge interact with and shape each other. Pedagogical content knowledge (PCK) depends on disciplinary knowledge; instructors cannot build PCK about a topic if they lack sufficient disciplinary expertise (e.g., van Driel et al., 1998; Baumert et al., 2010; Depaepe et al., 2013; van Driel et al., 2023). Pedagogical knowledge (PK) can also contribute to PCK development. Instructors who rely on PK about students learning through opportunities to apply their knowledge and explain their thinking are more likely to engage students in work that elicits their ideas (e.g., through writing, talking) and then intentionally consider the substance of those ideas (e.g., circulating and eavesdropping, asking students probing questions). Due to this extensive exposure to students’ ideas, these instructors learn what ideas students tend to have about a topic and what about the topic is especially challenging (i.e., build their PCK about student thinking) and do so more quickly than other instructors (e.g., e.g., Chan & Yung, 2015; Gehrtz et al., 2022; Waugh et al., 2025). This acts as a positive feedback loop because more extensive PCK and PK enable instructors to design in-class tasks that better target what is most difficult about a topic and seek greater access to detailed student thinking, which can support further PCK development (Waugh et al., 2025). Lastly, components within these domains of knowledge interact. For example, an instructor’s PCK about instructional strategies can be informed by their PCK about student thinking, and tighter links between these components reflect more expert knowledge (Sickel & Friedrichsen, 2018; Waugh et al., 2025)

### Operationalizing Active Learning

Currently, the field lacks consensus about what constitutes active learning (Cooper, 2016), with some work including any strategy in which students do more than just listen (e.g., Andrews et al., 2011; Freeman et al., 2014), others specifying a list of possible instructional strategies (e.g., Driessen et al., 2020), and others seeing it as an ecosystem with clearly delineated components (Lombardi et al., 2021). In this study, we operationalize “active learning” by considering the intellectual work that instruction requires of students, drawing on theory from cognitive science (Chi, 2009; Chi & Wylie, 2014). We propose that this approach is applicable across a wide range of courses, theoretically grounded, and attends to differences known to impact student learning, therefore providing one important way to distinguish important nuance in active-learning instruction. The ICAP framework distinguishes between three levels of active learning (Interactive, <u>C</u>onstructive, and <u>A</u>ctive) and listening (<u>P</u>assive). The ICAP framework is agnostic about the instructional strategy used (i.e., individual writing, small group work, worksheet activities, clicker questions, case studies) and instead centers the nature of the intellectual work asked of learners, as that is what influences learning. In <u>P</u>assive intellectual work, students watch and listen. <u>A</u>ctive intellectual work encompasses recalling information, physical movement, copying verbatim notes, and algorithmic problem solving. <u>C</u>onstructive intellectual work involves a learner generating knowledge beyond what has been presented to them, either individually or with others. This could be drawing a concept map, explaining their reasoning, justifying claims with evidence, interpreting graphs, etc. Interactive intellectual work occurs when learners engage in constructive work with others, making contributions that build upon the contributions of their collaborators (Chi & Wylie, 2014). This occurs during some but not all group work and may include debating a position, evaluating someone’s claims, or elaborating on another’s explanation (Menekse & Chi, 2019). Constructive and Interactive opportunities both require students to generate knowledge and can collectively be referred to as opportunities for “generative” work. Prior work demonstrated that interactive opportunities were exceedingly rare in introductory biology classrooms (Jackson, Donham, & Andrews, 2026), so the analyses in this paper focus on the distinction between active and generative active learning.

The ICAP framers hypothesized that higher levels of intellectual work support deeper learning (i.e., Interactive > Constructive > Active > Passive; Menekse et al., 2013; Chi & Wylie, 2014). The three levels of active learning are hierarchical, with interactive work requiring constructive work, which requires active work. Controlled comparisons of student learning resulting from engaging in different levels of intellectual work have repeatedly shown that opportunities for generative work can have greater potential to foster deep learning and the ability to apply knowledge in new scenarios than active or passive opportunities (e.g., Menekse et al., 2013; Chi & Wylie, 2014; Wiggins et al., 2017; Menekse & Chi, 2019). Realistically, most college courses engage students in more than one level of intellectual work, with each potentially playing an important role in supporting learning; we lack empirical evidence about the most effective ratios of tasks at different ICAP levels for a given context (Thurn et al., 2023; Jackson, Donham, & Andrews, 2026). However, opportunities for generative work are likely necessary to reach the goals of college courses, which typically aim for more than memorizing and recalling information. Compared to the broad definitions typically used, ICAP provides greater resolution for operationalizing “active learning” for researchers and instructors by distinguishing between types of intellectual work and proposing how they impact student learning.

### Study Goals

Though higher educational systems implicitly assume that disciplinary expertise is sufficient for effective instruction, research in K12 and undergraduate STEM contexts suggests that PK and PCK also play influential roles. An important next step in advancing our understanding of the role of teaching knowledge in high-quality instruction is investigating the link between student learning and these bodies of knowledge, which has yet to be systematically investigated in college STEM courses.

This large-scale study examined teaching knowledge, aligned instructional practices, and student learning, and how they related to one another, in introductory biology courses around the country. We undertook this work in courses using active learning to advance the field’s understanding of what teaching knowledge and practices support student learning in these contexts. We used established and in-depth approaches, both qualitative and quantitative, to elicit and measure teaching knowledge (Alonzo & Kim, 2016; Andrews et al., 2019; Waugh et al., 2025). We also adapted a theoretically grounded approach to systematically analyze the nuance of active-learning opportunities in video-recorded lessons (Morris & Chi, 2020; Jackson, Donham, & Andrews, 2026). Lastly, we measured student learning using a pre/post-test design with research-based concept inventories. We used these data to test four hypotheses about the relationship between teaching knowledge and student learning. We hypothesized that the following bodies of knowledge would predict student learning gains:

⍰ pedagogical knowledge of how people learn,
⍰ pedagogical knowledge of monitoring thinking,
⍰ pedagogical content knowledge about student thinking, and
⍰ pedagogical content knowledge about instructional practices.

We then tested whether instructional practices mediated any identified relationships between teaching knowledge and student learning.

## METHODS

This work was determined by the Institutional Review Board at the University of Georgia to be exempt (PROJECT00000297).

### Instructor Participants

Participants included 57 introductory biology instructors from 44 institutions across the United States. We measured teaching knowledge for all participants and used a reduced sample to test hypotheses, as described below in *Measuring Student Learning*. Table S1 contrasts the sample of 57 instructors and the sub-sample. As they were similar, we report details about all instructors here, noting places where the sub-sample differed notably.

Instructors taught at public (n = 37, 84%) and private institutions (n = 7, 16%), and the sample overrepresented minority-serving institutions (n = 13, 30%). The Carnegie classifications of institutions included Research 1: Very high research activity (n = 25, 57%), Research 2: High research activity (n = 14, 32%), and Research college and university (n = 5, 11%). Courses enrolled an average of 164 students, (SD = 97) with instructors in the sub-sample teaching slightly larger classes on average (mean = 183, SD = 99). Most courses (n = 38, 67%) used peer learning assistants.

Instructors had a wide range of prior experiences related to teaching. On average, 72% (SD = 23%) of participants’ formal positions focused on teaching, with a range from 20% to 100%, and they had taught college biology courses for an average of 27 terms (SD = 19, range = 0 to 70). The majority (84%) reported previously participating in 40 or more hours of teaching professional development and 60% (n = 34) had led teaching professional development. Some had engaged in formal training in teaching as a graduate student (n = 21, 37%) and this was slightly more common in the sub-sample (n = 15, 44%). About a quarter of instructors had published peer-reviewed discipline-based education research (n = 14, 25%) and/or biology course materials or lessons (n = 15, 26%).

Instructors represented a range of social identities, though the sample of instructors was less diverse than their sampled students. Most instructors identified as women (63%, n = 36), with the rest identifying as men (37%, n = 21). Most instructors identified as White: European (88%, n = 50), with three or fewer participants identifying as White: Middle Eastern, Latiné: South American, Latiné: Chicanx/Mexican, Asian: Indian, Asian: Korean, Asian: Chinese, African American/Black, and Jewish (Table S1). Appendix A includes the complete instructor survey used to gather these data.

We recruited participants by emailing introductory biology instructors at institutions with 10,000 or more students. The email invited responses from instructors who taught large (>50 students) introductory biology courses that (a) included some active-learning strategies, and (b) taught concepts related to at least one of the following: natural selection, genetics, molecular & cell biology. Participants agreed to participate in two hour-long virtual interviews, complete a survey, be video recorded for three class periods, help recruit a local videographer, and recruit and incentivize student participation in pre– and post-surveys. We conducted a short virtual onboarding meeting to coordinate, including identifying the class periods to be filmed out of those that covered the focal content (i.e., natural selection, genetics, molecular & cell biology). We offered $250 in monetary incentive for participation and access to de-identified data about student performance on a pre-and post-test concept inventory. We collected data across five terms, from Fall 2021 through Fall 2023.

### Student Participants

Instructors recruited their students to respond to two surveys by announcing the study verbally in class and through learning management systems. They offered a small amount of course or extra credit to students who completed the surveys. Students could earn this credit whether or not they consented to have their responses included in research.

We asked students to share information about themselves on the pre-test, including their race/ethnicity, gender, first-generation status, and high school GPA (see survey questions in Appendix B). The final sample for analyses of student learning included 2,586 students across 34 courses (Table S2). Twenty-eight percent of students identified as men (n = 723), and 72% (n = 1,863) identified as women, non-binary, transgender, or a self-described identity. We used these two gender categories for statistical modeling to ensure that students with minority gender identities were not erased from our analysis (Casper et al., 2022). More than half of students identified as White (n = 1,437, 56%), 21% (n = 547) as Asian (see Table S2 for further disaggregation), 17% (n = 439) as Latiné, 8% (n = 217) as Black/African American or African, 5% (n = 130) as Middle Eastern, and 2% (n = 50) as Native American. Another 3% of students (n = 75) provided identities that could not be readily grouped or declined to state their racial/ethnic identities (see Table S2 for examples). Percentages sum to more than 100% because students could report multiple identities. Seventy-three percent (n = 1,882) of students had a parent or guardian who had completed a 4-year college degree, and 27% did not.

### Measuring Teaching Knowledge

We elicited teaching knowledge through two instructor interviews and used systematic content analysis of interview transcripts and rubrics to quantify this qualitative data for statistical modeling. We interviewed instructors before and after one lesson using protocols designed to elicit pedagogical knowledge (PK) and pedagogical content knowledge (PCK) used in planning, implementing, and reflecting on instruction. This approach to eliciting knowledge, modeled after Alonzo & Kim (2016), ensures that the knowledge elicited closely relates to the practice of teaching. In contrast, other approaches, such as pen-and-paper tests or analyses of lesson plans, may not capture the knowledge that instructors actually apply in their teaching (Chan & Hume, 2019). We interviewed instructors about one class period focused on content aligned with the concept inventory used to assess student learning in their course. We worked with instructors to identify a lesson within the aligned content that was typical of their teaching and that allowed for a pre– and post-lesson interview, as well as pre– and post-surveys of students. We refer to this as the “target lesson.”

We (C.D., T.C.A) conducted a pre-lesson interview before the target lesson, typically 1-2 business days prior. Interviews lasted 30 – 60 minutes and occurred virtually. We used a semi-structured interview protocol designed to elicit PK and PCK (see full protocol in Appendix C). Instructors provided lesson materials (e.g., slides, handouts) ahead of the interview and we tailored questions to their lesson. We elicited PK using questions such as “Talk to me about how or why [specific instructional strategy] helps students learn.” We tailored the phrase in brackets based on the shared class materials. We elicited PCK using questions like “Students can have productive and unproductive ideas about a topic. What ideas about [this topic] do students bring to this lesson?” tailoring the section in brackets to lesson topics.

We (C.D., T.C.A) conducted a post-lesson interview shortly after the target lesson, typically within 1-2 business days. This interview involved stimulated recall, which uses video clips to stimulate memory recall of moments in time (Calderhead, 1981). We showed participants video clips from the target lesson to put them back in the headspace of the lesson and help them remember what they were thinking in real-time while teaching (Calderhead, 1981). We selected short clips, typically less than two minutes, using a set of criteria (Appendix D) that prioritized instances where instructors had access to student thinking. After asking instructors about their general impressions of the target lesson, we asked them to watch selected clips and share “everything you were thinking as you were teaching” from the moment in the clip. Then we asked specific questions about the clip. We repeated this for three to six clips. The number of clips depended on their length and the number of instances in the lesson that met the criteria (Appendix D).

Since the content of clips varied by instructor, we could not use the exact same semi-structured interview for each participant. Instead, we ensured that each interview elicited PK and PCK by including a minimum number of questions from a pool of questions designed to elicit each (see full protocol in Appendix D). Questions designed to elicit PK included “What are you trying to achieve as you interact with students in this moment?” Questions designed to elicit

PCK included “What were students easily understanding about [specific topic] and where were they struggling at this point in the lesson? How did you know that?” We tailored the phrases in brackets to the topic highlighted in the video clip. Post-lesson interviews lasted 45 – 70 minutes and occurred virtually. We used audio recordings to create verbatim transcripts of pre– and post-lesson interviews through the transcription service Temi and checked them manually for accuracy.

We conducted systematic content analysis of interview transcripts using a codebook developed in a related study (Table S3, Waugh et al., 2025, 2026). The codebook included separate codes to capture the four types of teaching knowledge examined in this study (Figure 1, PK about how people learn, PK about monitoring thinking, PCK about student thinking, and PCK about instructional strategies). At least two coders (C.D., A.C.C., T.C.A.) independently coded each transcript (n = 114) and discussed all disagreements to consensus. Coders had no knowledge of the results of systematic analyses of instructional practices, nor knowledge of student learning findings. We used MaxQDA to organize qualitative analyses. The outcome of these analyses were fully coded transcripts, documenting evidence of the knowledge used by instructors in the planning, implementing, and reflecting stages of teaching.

We hypothesized that these four types of teaching knowledge would predict student learning gains (Figure 1). Testing these hypotheses required quantifying teaching knowledge for statistical modeling, which we achieved by creating rubrics to evaluate the quality of each type of knowledge. We used four rubrics, one for each type of teaching knowledge studied (Tables S4 – S7). We developed three of these rubrics in related studies (Waugh et al., 2025, 2026), and one for this study (monitoring thinking), and the development of each relied on both existing research-based theory and the variation in our data. We applied the rubrics separately to the pre-lesson and post-lesson interviews, as instructors sometimes demonstrated knowledge in planning instruction during the pre-lesson interview that they did not later demonstrate in the post-lesson interview as they recalled and reflected on instructional decision making. We then summed the scores for pre– and post-lesson to create a total rubric score for each type of knowledge for each participant. In brief,

⍰ Drawing on the ICAP framework as an analytical lens (Chi & Wylie, 2014), high scores on the rubric for PK about how people learn indicated that instructors relied on multiple distinct ideas about students learning from engaging in generative work (i.e., constructive and interactive levels of ICAP), and low scores indicated that instructors relied instead on ideas about activity and recall contributing to student learning (i.e., active level of ICAP). Scores could range from two to ten (see details in Table S4).
⍰ High scores on the rubric for PK about monitoring thinking indicated that instructors shared multiple ideas about aiming to monitor the substance of student thinking during class, and low scores indicated that instructors only aimed to monitor student thinking to make broad evaluative judgments. Scores ranged from two to eight (see details in Table S5).
⍰ High scores on the rubric for PCK about student thinking indicated that instructors used ideas about student thinking that were based on evidence and/or observations of students (i.e., student-validated ideas) about a greater number of lesson topics, and low scores indicated an absence of student-validated ideas. Scores ranged from two to eight (see details in Table S6).
⍰ High scores on the rubric for PCK about instructional strategies indicated that instructors shared ideas about multiple topic-specific instructional strategies that accounted for student thinking, and low scores indicated an absence of ideas about topic-specific instructional strategies that accounted for student thinking. Scores ranged from two to eight (see details in Table S7).

The outcome of this part of our methodology was a score for each type of PK and PCK for 57 instructors.

### Measuring Aligned Instructional Practices

We measured instructional practices by filming multiple class periods, collecting lesson materials, and systematically analyzing practices. We aimed to video-record and collect materials for three class periods for each instructor, including the target lesson and previous and/or subsequent lessons. We asked the instructor to identify a potential videographer and then we trained the videographer, provided equipment, and compensated them for their time. Videographers filmed from the back of the classroom using a handheld HD camcorder on a tripod. Instructors wore a lapel microphone that transmitted audio to a receiver connected to the camera, providing clear audio of the instructor throughout the class period. The videographers followed the instructor if they moved around the classroom but avoided zooming in and out to maintain a view of the classroom.

We analyzed video lessons and materials (e.g., slides, handouts) to capture the nature of the intellectual work that instruction required of students. We focused on this nuance in active-learning instruction because it is theoretically grounded and aligned with PK about how people learn. It offers a more nuanced characterization of active learning than most studies, which have documented time that is not lecture or which general strategies are used. We pursued two methodological advancements on prior approaches. First, we adapted an approach that uses ICAP as an analytical framework to evaluate the level of intellectual work that in-class tasks ask of students (Morris & Chi, 2020), as described in Jackson, Donham, and Andrews (2026). Tasks include all questions, cases, problems, activities, etc. We coded the time that the instructor asked students to work on each in-class task as active (asking student to recall information and/or complete basic algorithmic problem solving), constructive (asking students to generate something beyond what has been presented to them) or interactive (asking students to do constructive work with back-and-forth contributions in which they build on others’ ideas).

The second advancement we made was to adopt a fine-resolution time frame to more precisely document opportunities available to students. We coded the intellectual work required of tasks in 15-second time segments (i.e., an 8-fold increase in resolution compared to standard 2-minute segments). This coding captured every instance in which students had time to work on a task (e.g., question, problem, case), including tasks presented on slides, handouts, and verbally. A team of coders refined this protocol using practice videos, coding independently and then discussing all disagreements to come to consensus. Once the protocol was finalized, pairs coded 25% of the dataset (n = 40 videos) and calculated IRR as Cohen’s Kappa (McHugh, 2012). The average kappa for each coding pair was greater than 0.8 and pairs discussed all disagreements to consensus. We then coded videos independently. To maintain high reliability, we coded every fifth video as a team, discussing all disagreements to reach consensus. Two or more coders also analyzed any segment of any class period in which students worked on more than one task in the same time frame.

In total, coders analyzed 160 class periods, including 56 class periods analyzed by more than one coder. The average Cohen’s Kappa was 0.85 (SD = 0.02), and no coding pair had a Kappa less than 0.8. Opportunities for interactive work were exceptionally rare, with just one instance in one class period across all participants examined (Jackson, Donham, & Andrews, 2026). Therefore, we collapsed constructive and interactive opportunities into a generative work category. For each instructor, we calculated the percentage of 15-second segments that students had opportunities for active work and generative work, across all recorded class periods.

As described below (see *Statistical Modeling to Test Hypotheses* and *Results*), we tested whether class time dedicated to generative work mediated the relationship between PK about how people learn and student learning gains. We expected that instructors demonstrating more knowledge of how people learn—who shared a range of ideas about the learning value of generative intellectual work—would create more opportunities for students to engage in generative work, which would support more conceptual learning. This expectation draws on the ICAP framework and empirical evidence demonstrating deeper learning from generative versus active opportunities (e.g., Chi, 2009; Menekse et al., 2013; Chi & Wylie, 2014). We quantified this as the percentage of 15-second segments that students had opportunities for generative work, across all an instructor’s recorded class periods.

### Measuring Student Learning

We collected data about student learning using a pre/post-test design and research-based concept inventories. We used concept inventories, rather than grades, because researchers carefully design concept inventories to assess deep conceptual understanding. They tend to be more challenging than course assessments because the wrong answers represent common naïve ideas about the topics. In addition to being better assessments of learning, concept inventories are more likely to capture the sorts of gains that active learning is best suited to facilitate, whereas instructor-written assessments in introductory biology largely measure recall and basic comprehension (e.g., Momsen et al., 2010; Momsen et al., 2013; Uminski et al., 2024).

We collected data about student learning using three concept inventories that assess topics commonly taught in introductory biology courses and used psychometric approaches to make data across courses comparable, as described below. We sought a large sample size and therefore needed to include courses that taught different content. Since the curriculum is not standardized across introductory biology courses, we could not use a single concept inventory in every course we studied. We used concept inventories for which there was published evidence of the validity and reliability of their results in introductory biology contexts, the Conceptual Assessment of Natural Selection (CANS; Kalinowski et al., 2016), Genetics Concept Assessment (GCA, Smith et al., 2008), and the Introductory Molecular and Cellular Biology Assessment (IMCA, Shi et al., 2010). Researchers developed and refined each of these concept inventories based on faculty input and student interviews that confirmed that items elicited the intended response processes (i.e., response process validity). The instruments demonstrated acceptable psychometric properties using classical test theory or item response theory, and had high reliability (Smith et al., 2008; Smith & Knight, 2012; Shi et al., 2010; Kalinowski et al., 2016). We removed a few items from the IMCA prior to data collection because they tested memory recall rather than conceptual understanding (see Table S8 for a list of items). Though these instruments certainly have room for improvement (see Zuckerman & Sbeglia, 2024), they were the best available forced-response instruments appropriate for our study at the time.

We identified the best aligned concept inventory for each course through conversation with the instructor and by reviewing their schedule of course topics. We administered the pre-test prior to the first class period that taught any content assessed in the concept inventory and the post-test after all class periods that taught this content. We matched students pre- and post-test responses, excluding all responses that could not be matched. We then excluded courses in which fewer than 25% of students had completed both the pre– and post-test, resulting in the sample of 57 courses, after excluding six courses with lower response rates. Response rate for included courses ranged from 26% to 82%, with an average of 52.6% (SD = 13.6%). We also excluded non-effortful student responses to increase the reliability of the scores. We excluded any student who spent less than 10 minutes on the pre or post-test. These tests included at least 30 content questions, plus questions about sense of belonging and student demographics. We did not expect students to be able to read every question (with answer choices) in less than 10 minutes. This removed 1,523 responses, reducing student responses to 3,998 from a sample of 5,521 matched pre/post-test responses.

We started our analysis of student learning with psychometric modeling of data from all three concept inventories concurrently, using only post-test data. We used post-test data because we expected the instruments to be more robust measures of knowledge after students had an opportunity to learn the material, which reduces guessing and aberrant responses. The psychometric modeling process involved (1) calibrating multiple item response theory (IRT; Embretson & Reise, 2000) models and comparing fit; (2) removing poorly functioning items; and (3) assessing measurement invariance. Rather than traditional percent correct scoring, we choose IRT models for psychometric modeling to allow for valid comparisons of student learning across the three inventories and to account for item characteristics.

In the first step, we concurrently calibrated two models: one-parameter logistic (1-PL) and two-parameter logistic (2-PL). The 1-PL model is a sub-model of the 2-PL and only includes a difficulty parameter, whereas the 2-PL model also includes a discrimination parameter. For each item, the difficulty parameter indicates the probability that a student with average knowledge will answer the item correctly. The discrimination parameter indicates how well the item distinguishes between students with low and high knowledge levels. These IRT models generate an ability estimate for each student. In this analysis, these ability estimates can be interpreted as student knowledge of biology concepts. For this initial calibration, we assumed measurement invariance across the courses that completed different concept inventories. Model fit comparisons indicated that the 2-PL model had better fit, with a significant likelihood ratio test (X^2^ = 2267.9, df = 62, *p* < 0.001) and both AIC and BIC preferred the 2-PL model. We therefore moved forward with the 2-PL model. Next, we examined item parameter estimates and removed poorly functioning items until all remaining items were acceptable. Poorly functioning items were defined to either have very low discrimination estimates (< 0.10) or extremely high difficulty values (> 5). Based on these analyses, we removed one item from the IMCA and 11 items from the GCA (item numbers in Table S8).

Lastly, we assessed measurement invariance for a special set of common items, called anchor items. Since students in participating courses completed one of three different concept inventories, we needed a way to make their scores on these different assessments comparable. We achieved that with anchor items and concurrent calibration using an IRT model. In addition to the concept inventory aligned with their course, each participating student completed a handful of items from the other two concept inventories used in the study. For example, a student who completed the IMCA additionally completed five questions from the CANS and six items from the GCA, on the pre– and post-test. We selected these items to span the concepts in each inventory and to represent a range of difficulty. Therefore, each student completed a common set of 17 questions (i.e., the anchor items), which we could then use to create a common scale of difficulty for all items across the three concept inventories, making students’ scores comparable regardless of the inventory they completed.

For these comparisons to be valid, students’ performance on the anchor items needs to be invariant regardless of what concept inventory they completed. This means that patterns of student performance should be similar on the common anchor items (i.e., invariant) regardless of the main concept inventory that we used to assess learning in the course. We examined this by conducting a differential item functioning analysis (DIF; Holland & Wainer, 1993). First, we fit a model with anchor items invariant and then fit a model with the anchor items freely estimated across groups. This test indicated that the non-invariant model had better fit, indicating that some anchor items were non-invariant (i.e., had different patterns of student performance between students in courses that completed different concept inventories). Next, we followed up with DIF hypothesis tests to assess which specific items were non-invariant. Two items from the GCA, three from the CANS, and two from the IMCA varied across groups (see item numbers in Table S8). We could not use data from these items for linking across inventories. At this point in the analysis, 44% of the GCA items (11/25) demonstrated poor functioning and the remaining GCA items had noticeably higher difficulties compared to the other two inventories. Therefore, we removed data from all courses using the GCA and repeated the psychometric modeling process with the IMCA and CANS assessments. This removal reduced the sample of courses for analyses that included student learning from 57 to 34. With only CANS and IMCA, the items functioned much better. Only one item was removed from IMCA due to poor functioning and five items showed non-invariance, leaving six anchor items to link the assessments. We could then use these six items to “anchor” a common scale for all items across the CANS and IMCA, with the relative difficulty of each item considered in relation to these anchor items.

After psychometric calibration was finalized, we could then calculate student ability scores (i.e., measure of knowledge) and learning gains (i.e., how much knowledge they gained). We computed individual ability estimates (i.e., scores) for each student on the pre– and post-test, using only the items from the concept inventory aligned with their course content (i.e., not the anchor items from other instruments). We calculated learning as normalized gain (Marx & Cumming, 2006), which was the post-test ability estimate minus the pre-test ability estimate divided by the highest observed ability estimate minus the pre-test ability estimate (Equation 1).

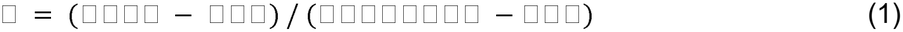

A small number of students had pre-test ability scores near the highest observed ability estimate (2.5). This is evidence of a ceiling effect, wherein the assessment cannot capture student growth because their ability approaches the maximum score of the assessment. We removed 17 students who had ability scores > 2.2 on the pre-test. The outcome of these steps was a normalized gain score for every student, representing the proportion of gains they had achieved out of the gains possible for them on the concept inventory aligned with their course.

### Statistical Analyses

We generated descriptive statistics to summarize the trends and variation in teaching knowledge and student learning. For teaching knowledge, we created histograms to display the distribution of scores for each type of knowledge. We also examined correlations among types of knowledge. We tested for relationships between each type of teaching knowledge and teaching experience, appointment type, and participation in teaching professional development, as these experiences and characteristics might contribute to teaching knowledge. We used correlation coefficients to examine the relationships among types of knowledge and between knowledge and terms of college teaching experience and percentage of formal position responsibilities dedicated to teaching. We used Wilcoxson rank sum tests, a non-parametric comparison, and t-tests, to compare knowledge scores between those with different prior development experiences. We tested for normality to determine which tests were appropriate. We compared knowledge scores between instructors who did and did not report the following experiences: had participated in 40+ hours of teaching professional development, had led teaching professional development, had formal training in teaching during graduate school, and had published discipline-based education research.

We calculated statistics to describe student learning gains. We determined the mean, median, standard deviation, minimum, and maximum normalized learning gains across courses and for courses tested with the CANS (Conceptual Assessment of Natural Selection) and IMCA (Introductory Molecular and Cellular Biology Assessment). We also used a boxplot to compare the distributions of courses using the CANS and IMCA.

We used hierarchical linear models to test each hypothesis, which account for the fact that students were clustered within courses. Instructors and courses are equivalent in these analyses. The use of hierarchical models was necessitated by intraclass correlations (ICCs) ranging from .05 to .06 and design effect size (DEFF) values ranging from five to six (Maas and Hox, 2005), which indicate that students within courses were related and that the within course correlations were non-negligible. For each model, the response variable was student learning, quantified as normalized gains. The predictor variable of interest was the quality of teaching knowledge, assessed using rubric scores (see *Measuring Teaching Knowledge*). We included the same covariates for each multilevel model to account for student– and course-level variation. Equations 2 and 3 display a general example of one of the hierarchical models. The Level 1 models included students’ race/ethnicity, gender, first-generation status, and high school GPA, as these variables can relate to student performance (e.g., Haak et al., 2011; Eddy et al., 2014; Donovan et al., 2018. Level 2 models included teaching knowledge, class size, time on topic, and semester of data collection. We included class size in recognition of the fact that active learning may be easier to enact effectively in a course with 50 students than in a course of 250 or more. We included time on topic to account for variation in how much instructional time was spent on the topics in the aligned concept inventory in each course. Instructors estimated the number of minutes they spent on the topics assessed by the concept inventory their students completed (see survey in Appendix A). We included the semester of data collection because we started data collection in fall 2021, when some courses were still affected by COVID-19 pandemic instructional changes. We worried that learning might be undermined by lingering challenges students faced in and out of class in the earlier semesters of data collection, whereas we expected that to be less true over two years later when we completed data collection. At Level 1, the outcome was individual student learning gains as predicted by student-level variables. At Level 2, class mean gains were predicted by class-level variables.

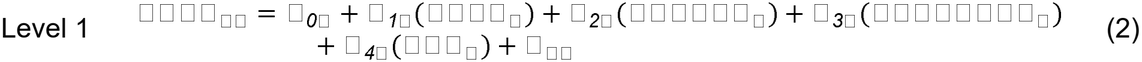

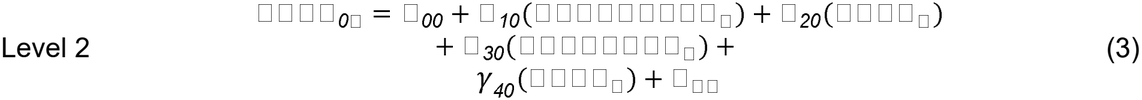

In cases where the data showed a significant relationship between teaching knowledge and student learning, we tested whether the relationship was mediated by aligned instructional practices. Mediation analysis tests whether the effect of one variable (teaching knowledge) on a response variable of interest (student gains) can be explained by a third variable (aligned instructional practices). Mediation analysis assessed: (1) the degree to which teaching knowledge and practices directly predicted student learning, and (2) the degree to which teaching knowledge predicted aligned instructional practices, and whether that accounted for the relationship between knowledge and student learning.

The mediation analysis for PK about how people learn revealed an interesting finding that we then explored further. We did so by examining the relationship between class time spent in active learning and student learning, using the same hierarchical linear modeling approach described above. We controlled for the same student– and course-level variables, so the only difference between these models and those described in Equations 2 and 3 was that the explanatory variable of interest was active learning rather than a type of teaching knowledge. We operationalized active learning as the proportion of class time dedicated to generative work opportunities and fit a model with a broader characterization that included the proportion of class time dedicated to active or generative work opportunities.

## RESULTS

This study aimed to test hypotheses about the relationship between types of teaching knowledge used by instructors and student learning gains in introductory biology courses (Figure 1). We first provide descriptive statistics about teaching knowledge and student learning gains. We then report the results of hypothesis testing about the relationship between teaching knowledge and student learning. For observed relationships between teaching knowledge and student learning, we tested instructional practices as a mediator. Lastly, following up on the findings about mediation, we describe observed relationships between active learning and student learning gains.

### Teaching Knowledge Among Active-Learning Biology Instructors

We characterized four types of teaching knowledge that participants used in planning, implementing, and reflecting on a target lesson, including pedagogical knowledge (PK)—which is generalizable across topics—and pedagogical content knowledge (PCK)—which is topic-specific. Table S3 includes the codebook describing the codes used in the rubrics and Tables S4-S7 include the rubrics.

### PK About How People Learn: Some Instructors More Extensively Use Generative Ideas

PK about how people learn includes instructors’ ideas about how learning occurs and how instructors foster learning, and it is useful across a range of topics. Our quantification of this type of teaching knowledge assigned higher scores to instructors’ ideas about the learning benefits of generative intellectual work (Figure 2B), using the ICAP framework as an analytic lens (Chi & Wylie, 2014). The generative ideas that instructors used included:

- Students learn from opportunities to practice using and otherwise applying their knowledge,
- Students learn from opportunities to explain their thinking to others, and
- Generative work allows students to recognize what they do and do not know.

**Figure 2.**
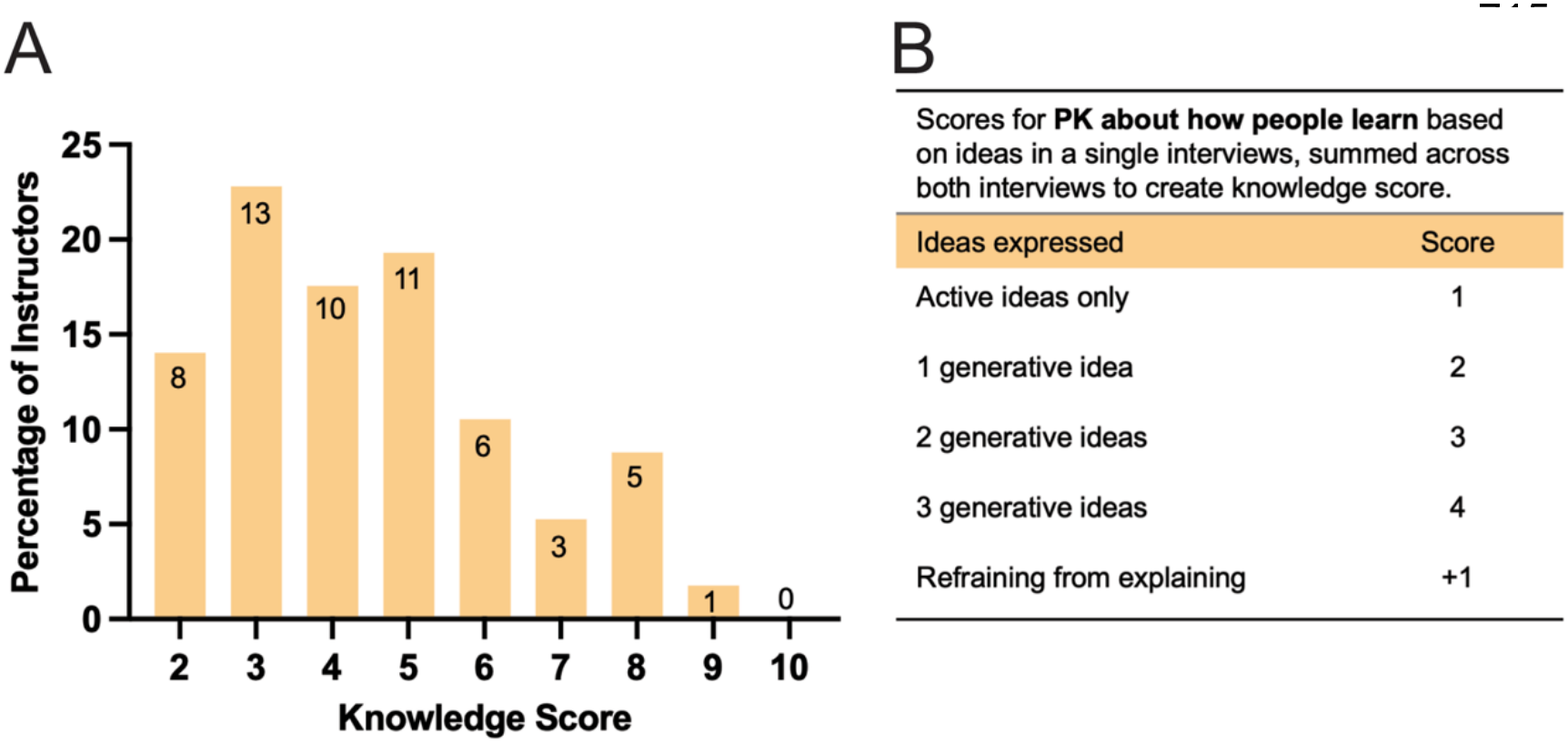
(A) Percentage of instructors with each score for PK about how people learn (N = 57). Numbers in bars are counts of instructors. (B) Simplified rubric used to determine knowledge scores. Total knowledge scores include the pre– and post-interview and could therefore be up to twice the highest value in the rubric. Possible scores ranged from 2 to 10. See full rubric in Table S4 and codebook in Table S3.

Some instructors additionally expressed the idea that effectively facilitating active learning involves keeping the onus on students for generative work, often by withholding instructor explanations. Sometimes instructors relied on this idea without expressing other generative ideas, so we quantified the presence of this idea by adding one point per interview using this idea (Figure 2B).

Considering knowledge apparent in the pre– and post-interview, possible rubric scores ranged from 2 to 10. The most common score was three (n = 13, 23%), which corresponds to an instructor using one generative idea in just one interview (i.e., pre– or post-lesson interview). The average score for PK about how people learn was 4.50 (SD = 1.88, n = 57), which was very similar to that of the subsample of instructors included in analyses of student learning (mean = 4.56, SD = 1.98, n = 34). The highest scores (score ≥ 6, n = 15, 26%) generally corresponded to instructors using two or more of the generative ideas in the bulleted list above in both interviews. Few instructors used all three of these generative ideas in both the pre– and post-lesson interview (i.e., score ≥ 8, n = 6, 11%), and none earned a score of 10 (Figure 2A). The lowest scoring instructors (score = 2, n = 8, 14%) did not share any generative ideas, instead expressing ideas about active learning working by breaking up lecture time, providing time for students to hear ideas from peers, and creating chances for struggle. Higher scoring instructors also often expressed these ideas, which are focused on the passive and active levels of the ICAP framework (Chi & Wylie, 2014) but distinguished themselves by also relying on generative ideas.

#### PK About Monitoring Thinking: Some Instructors Focus More on the Details of Students’ Ideas

PK about monitoring thinking includes ideas about why and how to access students’ biological ideas and is generalizable across topics. Our quantification of this type of knowledge assigned higher scores to instructors’ ideas about monitoring detailed student thinking (Figure 3B). For example, instructors described their plans to eavesdrop on small-group discussions to learn what was particularly difficult for students about a problem or described how they used a pre-class assessment to learn what ideas students had about a new topic. We assigned lower scores to ideas about gauging the accuracy of students’ ideas, such as using clicker questions to see how many students correctly answered or watching class progress on a question to get a sense of whether students were “getting it or not.” Scores ranged from 2 to 7, out of 8 possible, including knowledge used in the pre– and post-interview (Figure 3A). The average score for PK about monitoring student thinking was 4.25 (SD = 1.50, n = 57), which was slightly lower than that of the subsample of instructors included in analyses of student learning (mean = 4.47, SD = 1.48, n = 34). Instructors most commonly had scores of five (n = 13, 23%) and six (n = 12, 21%), which corresponded to expressing three or four ideas, respectively, about monitoring the details of students’ thinking across the pre– and post-lesson interviews (Figure 3B). In contrast, lower scoring instructors (score = 2, n = 10, 18%) only shared ideas about evaluating student understanding. High scoring instructors also shared intentions to evaluate student understanding, but this was in addition to aiming to investigate the details of student thinking.

**Figure 3.**
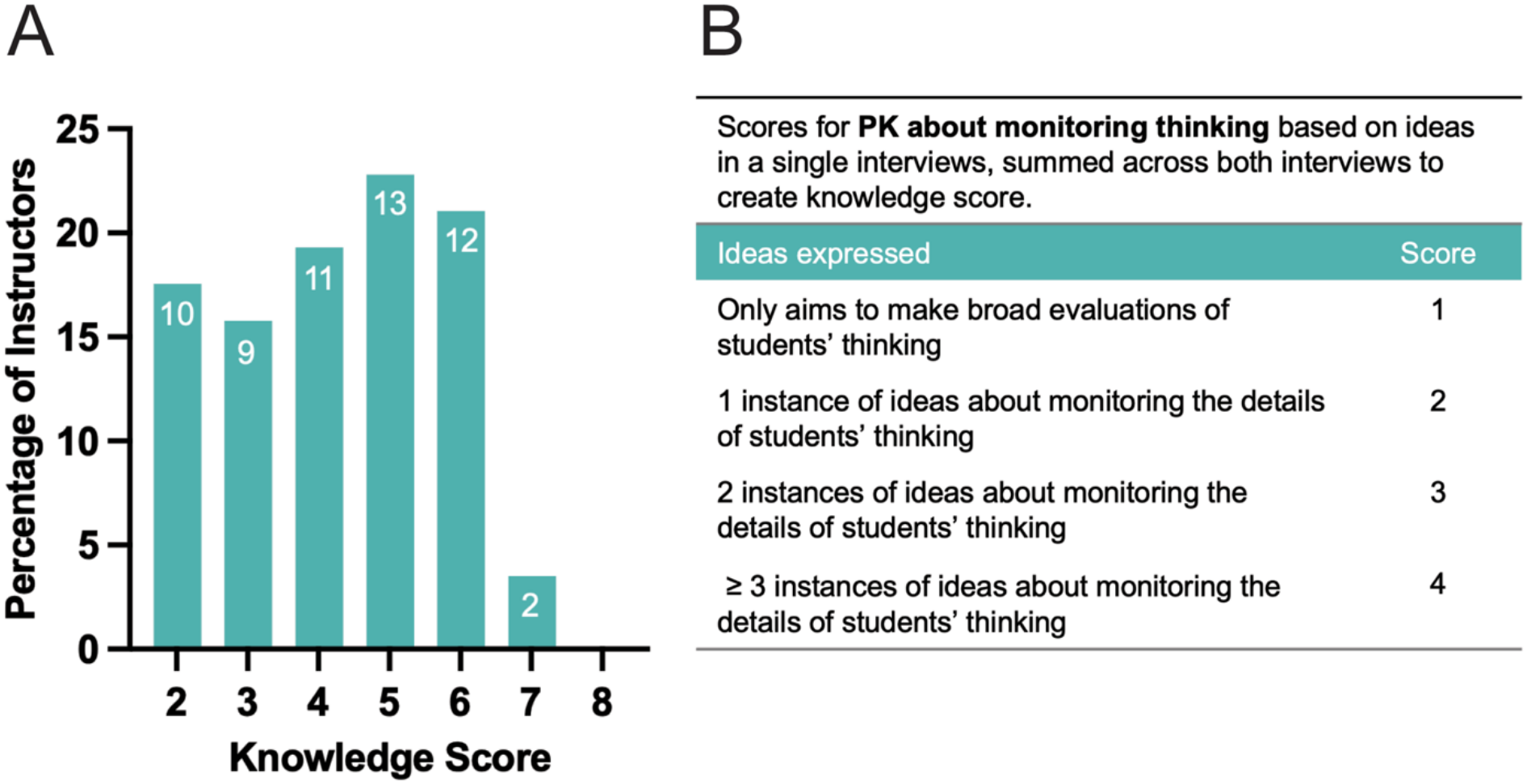
(A) Percentage of instructors with each score for PK about monitoring thinking (N = 57). Numbers in bars are counts of instructors. (B) Simplified rubric used to determine knowledge scores. Total knowledge scores include the pre– and post-interview and could therefore be up to twice the highest value in the rubric. Possible scores ranged from 2 to 8. See full rubric in Table S5 and codebook in Table S3.

#### PCK about Student Thinking: Some Instructors Rely on More Student-Validated Ideas

PCK about student thinking is topic-specific and encompasses instructors’ ideas about common naive ideas about a topic, what tends to be especially difficult about learning a topic, and how students’ ideas about a topic might change with instruction. Our quantification of this type of knowledge assigned higher scores for more extensive use of student-validated ideas about lesson topics (Figure 4B). Student-validated ideas draw on observations or evidence from students regarding their thinking about a topic and are distinct from assumptions or guesses about student thinking about a topic.

**Figure 4.**
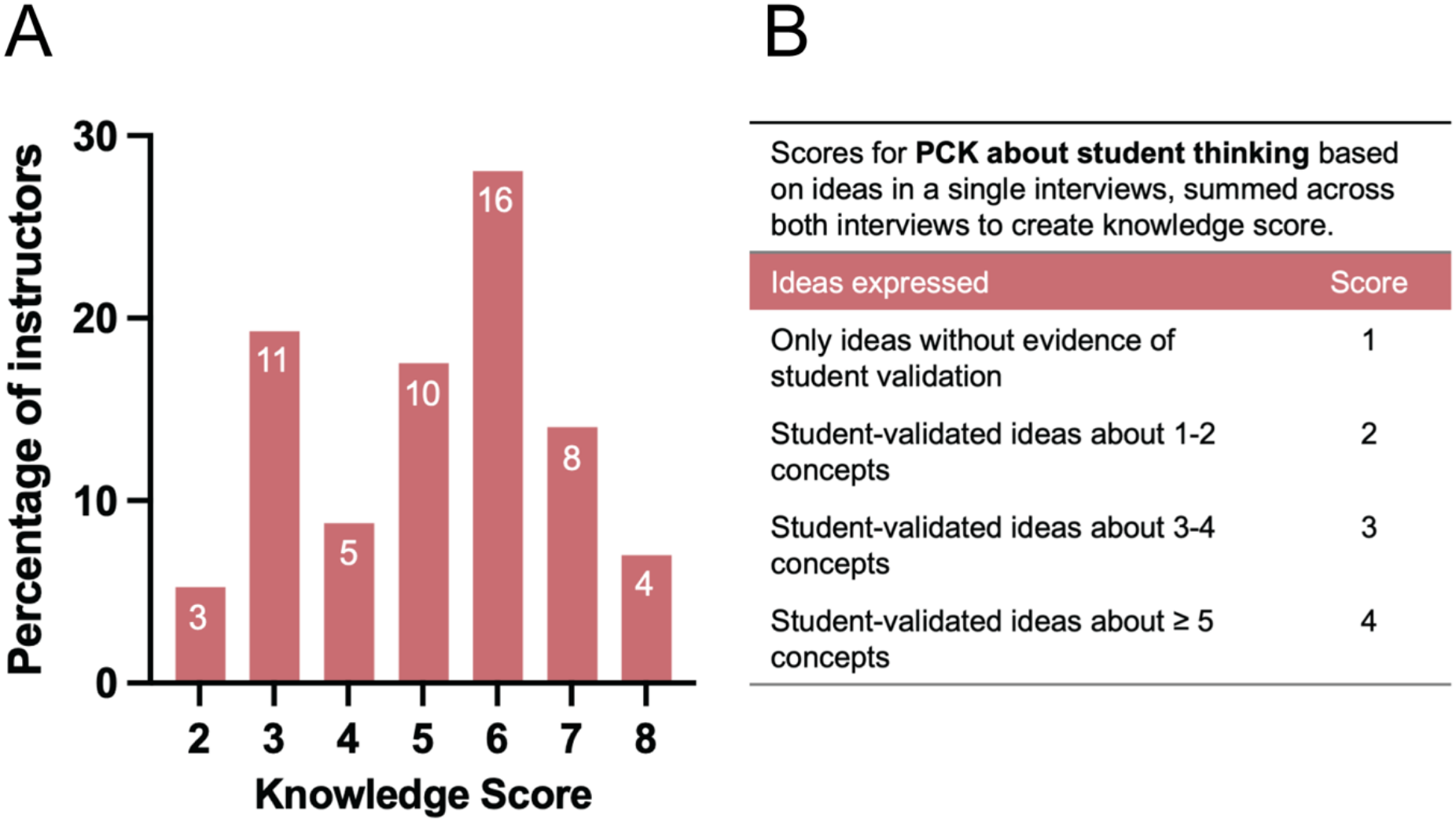
(A) Percentage of instructors with each score for PCK about student thinking (N = 57). Numbers in bars are counts of instructors. (B) Simplified rubric used to determine knowledge scores. Total knowledge scores include the pre– and post-interview and could therefore be up to twice the highest value in the rubric. Possible scores ranged from 2 to 8. See full rubric in Table S6 and codebook in Table S3.

Scores for instructors’ PCK about student thinking ranged from 2 to 8, spanning the full range of possible scores that document knowledge in the pre– and post-interview (Figure 4A). The average score for PCK about student thinking was 5.14 (SD = 1.68, n = 57), which was similar to that of the subsample of instructors included in analyses of student learning (mean = 5.26, SD = 1.58, n = 34). The most common score was six (n = 16, 28%), corresponding to the use of student-validated ideas about at least two topics in the pre– and post-lesson interview, and as many as more than five in a single interview (Figure 4B). Instructors with the highest possible score (8, n = 4, 7%) used student-validated ideas about five or more lesson topics in both the pre– and post-lesson interview. In contrast, instructors with the lowest score (2, n = 3, 5%) expressed no student-validated ideas in either interview. Instead, what they knew about students’ thinking regarding lesson topics came from assumptions and guesses.

#### PCK about Instructional Strategies: Some Instructors Better Connect Strategies to Student Thinking

PCK about instructional strategies includes instructors’ awareness of strategies for teaching a specific topic, such as questions, cases, examples, analogies, or visuals that facilitate student learning. Our quantification of this type of knowledge assigned higher scores to ideas about instructional strategies that specifically or broadly accounted for insights about student thinking. For example, an instructor might explain that they selected or designed a particular in-class question based on what they know about why students find a topic difficult (i.e., specifically accounting for student thinking, Figure 5B). Or an instructor might explain how they spent more class time on a topic because they knew it was often difficult for students (i.e., broadly accounting for student thinking, Figure 5B). In contrast, instructors shared other ideas about topic-specific instructional strategies unrelated to student thinking. Our quantification awarded the highest scores based on the use of ideas that specifically accounted for students’ thinking (Figure 5B).

**Figure 5.**
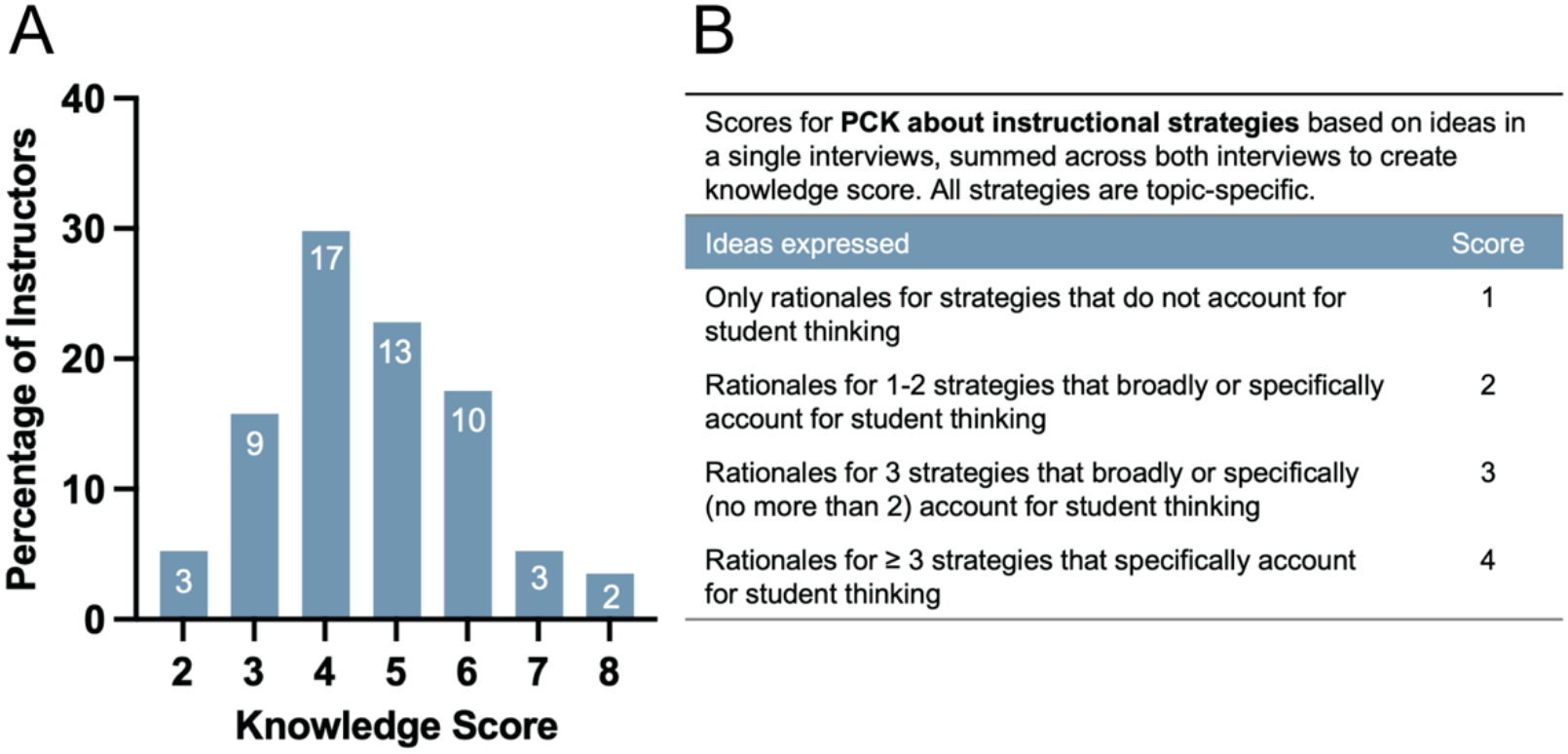
(A) Percentage of instructors with each score for PCK about instructional strategies (N = 57). Numbers in bars are counts of instructors. (B) Simplified rubric used to determine knowledge scores. Total knowledge scores include the pre– and post-interview and could therefore be up to twice the highest value in the rubric. Possible scores ranged from 2 to 8. See full rubric in Table S7 and codebook in Table S3.

Scored for PCK about instructional strategies ranged from 2 to 8, spanning possible scores, and encompassing knowledge displayed in the pre– and post-interview (Figure 5A). The average score for PCK about instructional strategies was 4.61 (SD = 1.41, n = 57), which was similar to that of the subsample of instructors included in analyses of student learning (mean = 4.79, SD = 1.27, n = 34). The most common score was four (n = 17, 30%), which corresponded to instructors using three or four ideas about topic-specific strategies that accounted for student thinking (broadly or specifically) across the pre– and post-lesson interview (Figure 5B). Instructors with a score of seven described three or more strategies specifically accounting for student thinking in at least one interview, and those with scores of eight did so in both interviews. In contrast, instructors with the lowest scores (2, n = 3, 5%) did not rely on any ideas about topic-specific instructional strategies that accounted for student thinking (Figure 5B).

#### Different Types of Teaching Knowledge Were Positively Correlated

We also examined the interrelationships among these bodies of teaching knowledge. PK about how people learn was significantly correlated with all other types of knowledge: PK about monitoring thinking (r = 0.39, 95% CI: 0.14, 0.59, p = 0.003), PCK about student thinking (r = 0.30, 95% CI: 0.04, 0.52, p = 0.02), and PCK about instructional strategies (r = 0.28, 95% CI: 0.02, 0.50, p = 0.03). Additionally, the two types of PCK were closely related (r = 0.59, 95% CI: 0.39, 0.74, p < 0.00001). PK about monitoring thinking was not significantly correlated with either type of PCK (Table S10).

### Prior Experiences Typically Did Not Predict Teaching Knowledge

Instructors’ positions and prior experiences did not predict their levels of teaching knowledge, for most variables examined. Among 57 instructors, neither the number of semesters of teaching experience nor percentage of appointment dedicated to teaching had a significant correlation with any type of teaching knowledge (Table S9). Teaching knowledge scores did not differ between instructors who did and did not report previous participation in 40+ hours of teaching professional development nor between those who had and had not published discipline-based education research (Table S9). For the most part, participants who had led teaching professional development had similar knowledge to those who had not, with the exception of PK about monitoring thinking, where those who had led teaching professional development had a median score of five compared to a median of four among those who had not (Wilcoxson rank sum test, W = 80.5, p = 0.03, Table S9). Formal training in teaching during grad school did not relate to teaching knowledge scores, except PCK about instructional strategies, which was significantly higher among instructors with formal training (mean = 5.4, SD = 1.18) compared to those without (mean = 4.3, SD = 1.16, t = –2.68, p = 0.01, Table S9).

### Student Learning Was Modest in Most Introductory Biology Courses

Across 34 introductory biology courses for which we could analyze student learning, the average normalized learning gains were 0.14 (SD = 0.10). Normalized gain considers pre-test performance and can be interpreted as the proportion of gains students achieved out of what they could have achieved (i.e., their realized improvement out of maximum possible improvement). Therefore, a normalized gain of 0.14 means that students, on average, realized 14% of the maximum gains they could have achieved between the pre– and post-test. Compared to calculating a raw gain score (i.e., post– minus pre– score), normalized gain has the advantage of accounting for differences in initial score. This is important because, mathematically speaking, a student with a lower pre-test score can achieve larger raw gains than a student with a higher pre-test score. The average normalized gain in this study, 0.14 corresponds to a student answering 50% of questions correctly on the pre-test and 57% correctly on the post-test, or a student answering 80% of questions correctly on the pre-test and 82.8% on the post-test. Over a third of the classes (n = 12, 35%) had normalized learning gains less than 0.10, meaning students gained less than 10% of the total gain they could have made. Only eight courses had average learning gains over 0.20 and only three had gains 0.30 or higher. Prior work has proposed that average normalized gain scores < 0.30 be considered “low gain” courses (Hake 1998). Learning gains were similar regardless of the concept inventory used to assess learning (Figure 6, Table S11).

**Figure 6.**
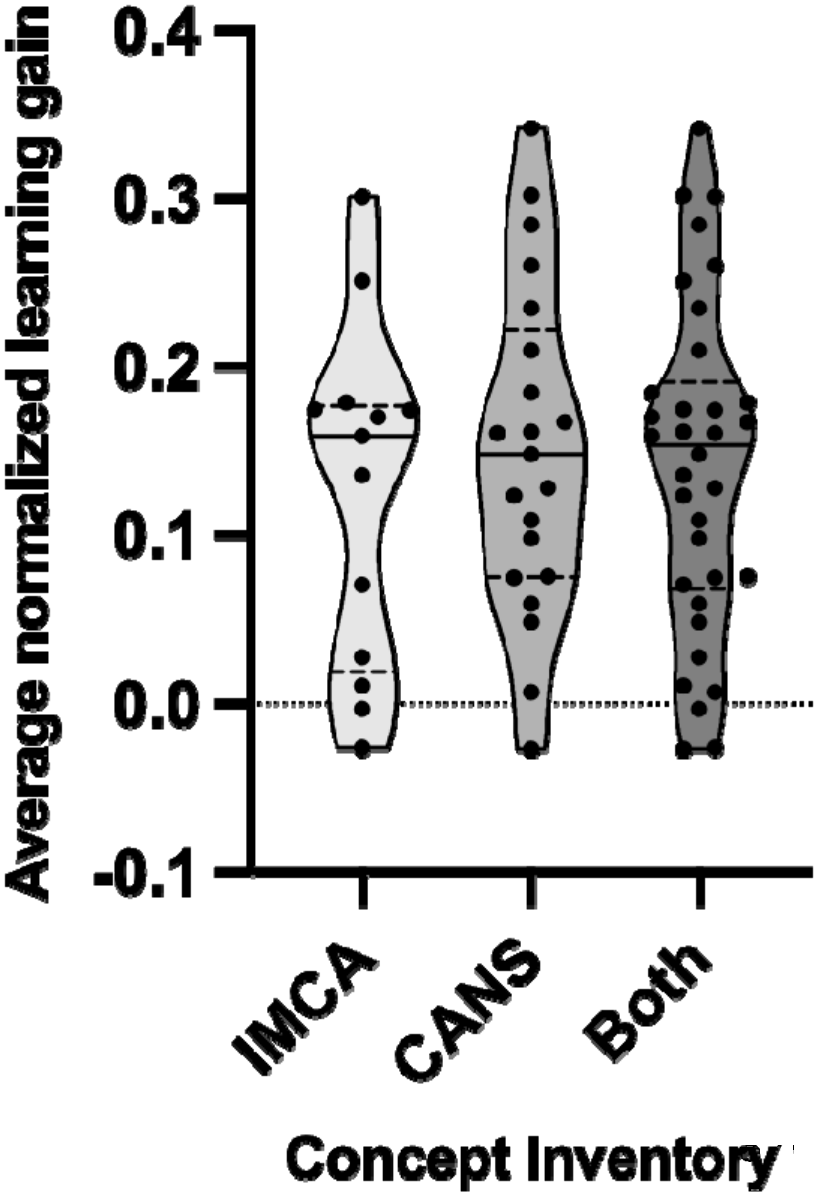
Distribution of learning gains, by concept inventory and across all courses. This violin plot shows the median (solid line) average normalized learning gain for courses. Students in each participating course completed either the IMCA (Introductory Molecular and Cellular Biology Assessment) or CANS (Conceptual Assessment of Natural Selection) concept inventory for their pre– and post-test. The width of the violin indicates the frequency of values, with wider areas representing greater frequency in the dataset. Dashed lines indicate quartiles and the top and bottom represent the highest and lowest values, respectively. Zero corresponds to no improvement in student performance between the pre– and post-test in a course. IMCA N = 13; CANS N = 21, Both N = 34.

### Instructor’s Pedagogical Knowledge About How People Learn, But Not Other Types Of teaching knowledge, Predicted Student Learning

Instructor’s PK about how people learn predicted students’ normalized learning gains (β = 0.021, SE = 0.009, *p* = 0.020), after controlling for student-level variables (i.e., race/ethnicity, gender, first-generation status, high school GPA) and course-level variables (i.e., time on topic, class size, semester of data collection). None of the control variables at the course-level significantly predicted student learning. This model estimated a 0.021 increase in average normalized learning gains for every 1-unit increase in an instructor’s PK about how people learn score. Holding other variables constant, this would mean that an instructor with a PK about how people learn score of 9 (the highest in our sample) would have students with predicted normalized learning gains 0.147 higher than an instructor with a PK score about how people learn of 2 (the lowest in our sample). Given that the average normalized learning gains in this study were 0.14, a difference of 0.147 in the magnitude of student learning between the most and least knowledgeable instructors in this sample is a meaningful effect, in addition to being statistically significant. This model explained substantial variance in student learning (*R^2^* = 0.291, N = 34 classes, N = 2,586 students). In contrast, the level 1 model with only student-level variables explained very modest variance in student learning (*R^2^* = 0.009). This suggests that classroom-level variables are better predictors of student learning than student-level variables. Furthermore, this model explains substantial variation in learning outcomes (29%), given the many individual, social, and other contextual variables likely to impact learning in any given term (see full regression results in Table S12).

We next tested whether the observed relationship between PK about how people learn and student learning was mediated by class time dedicated to generative work opportunities. Within this sample, the average proportion of class time dedicated to generative work was 0.13 (SD = 0.09), which was nearly identical to the practices in the larger sample of 57 instructors (mean = 0.13, SD = 0.10). When we added generative work time to the model, instructors’ PK about how people learn remained a significant predictor of student learning gains (β = 0.022, SE = 0.009, *p* = 0.021). PK about how people learn also predicted the amount of class time dedicated to generative work (β = 0.018, SE = 0.007, *p* = 0.013), but generative work time did not then predict student learning (β = 0.046, SE = 0.190, *p* = 0.807), as would be expected if this instructional practice mediated the relationship between knowledge and student learning. These findings indicate that PK about how people learn meaningfully predicts how much class time instructors dedicated to generative work. The model predicts that instructors with the highest PK about how people learn score (9) would dedicate 4.5 times more class time to generative work (16.2% of class time) than those with the lowest score (2; 3.6% of class time), all other variables held constant. The findings also indicate that PK about how people learn continued to meaningfully predict student learning gains, even when holding generative work time constant, meaning that this knowledge must affect other instructional practices as well. Lastly, the high standard error of the estimated effect of generative work time on student learning means that learning gains varied considerably among students within a course, regardless of class time dedicated to generative work. This model explained slightly more variance in student learning than the model with knowledge alone (*R^2^* = 0.357, N = 33 classes, N = 2,455 students, see full regression results in Table S12).

Other types of teaching knowledge did not predict student learning—not PK about monitoring thinking (β = 0.011, SE = 0.014, *p* = 0.415, *R^2^*= 0.163, Table S13), PCK about student thinking (β = 0.000, SE = 0.011, *p* = 0.980, *R^2^* = 0.140, Table S14), nor PCK about instructional strategies (β = 0.006, SE = 0.015, *p* = 0.669, *R^2^* = 0.148, Table S15). Each of these models included 34 classes and 2,586 students.

### Active-Learning Instruction Did Not Predict Student Learning Gains, Regardless of Type

Given the lack of relationship between generative work opportunities and student learning in the mediation analysis, we wanted to better understand how active-learning instruction related to student learning gains in this sample. We tested whether two quantifications of active-learning instruction predicted student learning. We examined the proportion of time instructors dedicated to generative intellectual work (as in the mediation analysis), as well as a broader characterization of active learning that included the proportion of class time dedicated to generative or active intellectual work. These models did not account for teaching knowledge. Neither class time dedicated to generative work (β = 0.200, *p* = 0.298, *R^2^* = 0.211, N = 33, Table S16), nor time dedicated to generative and active work predicted student learning gains (β = 0.087, *p* = 0.535, *R^2^* = 0.188, N = 33, Table S17).

## DISCUSSION

This study examined how teaching knowledge used in planning, implementing, and reflecting on instruction predicted the learning gains that students achieved in active-learning biology classrooms. We further considered the relationship between nuanced active-learning instruction and student learning. This is the first study to investigate which types of teaching knowledge predict student learning in undergraduate STEM classrooms. It is also the largest study to date to investigate how intellectual work opportunities relate to student learning in undergraduate courses. We first discuss the findings about teaching knowledge and then turn to insights about active-learning instruction and student learning in biology.

### Pedagogical Knowledge About How People Learn Matters for Student Learning

Instructors who fostered greater learning among students rooted their teaching in the idea that people learn by engaging in generative work. Instructors with higher PK about how people learn also created more opportunities for generative work in their lessons, which means that they successfully applied their PK to their teaching practice. This strongly suggests that knowledge beyond one’s disciplinary expertise matters for effective college teaching. Though cultivating PK about how people learn among faculty could be a mechanism for fostering greater student learning in biology, current practices for training, hiring, mentoring, and rewarding faculty may be inadequate. Currently, many practices in higher education implicitly assume that disciplinary expertise and a bit of experience is sufficient for effective teaching. As one example, departments often assume that faculty who excel at clearly communicating about their research—such as in a job talk—demonstrate their capacity for effective teaching. However, the expertise that predicted student learning in this study dealt with engaging students in generative work, which is a different intellectual task for the instructor than delivering a clear and compelling research seminar. More effective instructors relied on ideas about designing opportunities for *students* to apply their knowledge, explain their thinking, and reflect on what they know, while the *instructor* withholds their own explanations to maintain students’ opportunities for thinking. We encourage administrators, departments, and institutions to reflect on implicit assumptions about teaching expertise that are embedded in their practices, looking for opportunities to shift expectations and practices to position teaching as important intellectual work that requires expertise distinct from the expertise required for research.

As the first study examining the relationship between pedagogical knowledge and student learning in undergraduate STEM, this work raises many questions. Future work can test whether supporting faculty to develop their PK about how people learn translates into increased student learning in their courses, which suite of instructional practices act as the mechanism by which this teaching knowledge impacts student learning, and what aids instructors in consistently applying their pedagogical knowledge amidst the various challenges of teaching. Additional work will also be needed before any generalizations can be made beyond college biology education. Certain ideas about how people learn may be more prevalent in some disciplines (Hora, 2014). For example, one study found that 45% of biology instructors expressed the idea that students learn when they articulate their own understanding of a topic to someone else, whereas only 24% of mathematics and 22% of chemistry faculty shared this idea about how people learn (Hora, 2014). The pedagogical ideas used by our biology participants (see codes in Table S3) may not encompass the range of PK about how people learn among faculty across disciplines.

### How Do Faculty Develop PK about How People Learn?

If instructors can be more effective when they use PK about how people learn, it is unfair to ask them to continue in a system that lacks opportunities to develop this expertise. Teaching experience and teaching professional development are reasonable hypotheses for how faculty develop teaching knowledge, but neither correlated with PK about how people learn in this study (Table S9). In a longitudinal study, Waugh et al. (2026) similarly found that teaching experience did not necessarily result in the development of PK about how people learn. Furthermore, graduate school teaching experiences are unlikely to foster PK development (Okolie et al., 2020), as required teaching training for biology teaching assistants is typically limited to pre-semester workshops focused on policies, classroom management, and content (Schussler et al., 2015). Therefore, we should not expect new faculty to start their positions with robust PK about how people learn, nor to develop it from experience alone.

Unfortunately, common teaching professional development experiences were unrelated to instructors’ PK about how people learn (Table S9). Most instructors in this study had participated in more than 40 hours of teaching professional development, more than half had led teaching professional development, and about 40% had participated in formal teaching mentorship as a mentee and/or mentor. These instructors had invested considerably more time in their development as teachers (and the development of others) than typical college biology faculty, and yet these time investments did not predict their PK about how people learn. Furthermore, even in this sample of instructors with extensive teaching development experience (Table S1), there was considerable room to advance PK about how people learn (Figure 2). This raises the uncomfortable question: does typical teaching professional development translate into the instructor learning necessary to cultivate better student outcomes?

Teaching professional development designed specifically to foster PK about how people learn may be needed to cultivate this expertise. Currently there is sparse scholarship describing teaching professional development with these goals. Professional development more commonly addresses specific instructional practices, such as scientific teaching (e.g., Ebert-May et al., 2015; Owens et al., 2018), active learning (Pelletreau et al., 2018; Jackson et al., 2022), inclusive teaching, or alternative grading. It is uncommon for teaching development programs aimed at college faculty to assess their impact on participants’ thinking, including PK.

One approach to supporting the development of PK about how people learn would be to use the ICAP framework, which served as the analytical framework for quantifying PK in this study (see Chi & Boucher, 2023 for ICAP translated for teachers). Projects have used ICAP as a grounding framework for K12 teacher development, to mixed results. Teachers struggled to design generative (i.e., constructive and interactive) tasks in their own teaching after completing a research-based interactive online module and reviewing example lessons with questions targeting different ICAP levels (Chi et al., 2018). Teachers were more successful in identifying opportunities for adding generative tasks and implementing them effectively when they worked with researcher-created lessons and a one-on-one coach (Morris & Chi, 2020). These findings suggest that developing and using generative ideas about how people learn is challenging and may require tailored and intensive support.

Targeted self-reflection is another potential approach for fostering PK about how people learn. Qualitative investigation suggested that some faculty build PK about how people learn by reflecting on their own experiences of learning biology content when they had to teach it. As teaching challenged these instructors to engage in the generative work of explaining topics to students, they realized gaps in their own understanding and deepened their disciplinary knowledge (Waugh et al., 2026). Recognizing how these experiences supported their own learning, some instructors then aimed to create similar opportunities for their students to explain topics to each other in class, relying on ideas about creating opportunities for generative work (Waugh et al., 2026). These same ideas predicted student learning in this study. Future research is needed to investigate how PK about how people learn can be effectively fostered among current and future faculty, including the potential role of guided self-reflection.

On campuses and at professional society meetings, the most common teaching professional development opportunities are one-off workshops and for good reason—faculty can fit an hour or two into their busy schedules. However, a systematic review found that the impact of efforts to improve undergraduate STEM education are most effective if they engage faculty over the long-term (a semester or more) and specifically aim to shift faculty thinking (Henderson et al., 2011). Therefore, improving biology education will likely depend on long-term programs for faculty to develop their teaching expertise. In a setting where only research accomplishments matter for promotions and raises, many faculty will rationally opt to invest their time in research rather than intensive teaching professional development. Achieving widespread engagement may depend on these opportunities being recognized and rewarded.

### How Does an Instructor’s PK About How People Learn Support Student Learning?

We tested active learning as the mediating variable between teaching knowledge and student learning, focusing on the practice we expected to be most closely related to how we quantified PK about how people learn—class time dedicated to opportunities for generative work. Our methodology used a theoretically grounded operationalization of active-learning instruction, based on the ICAP framework, and a fine-scale resolution (i.e., 15-second time blocks) of students’ classroom experiences. Instructors’ PK about how people learn predicted the amount of class time that participants used for generative work in class. Yet this practice did not explain the relationship between teaching knowledge and student learning. Future work is needed to determine the suite of instructional practices that are impacted by an instructor’s PK about how people learn *and* predict student learning.

We hypothesize that PK about how people learn informs not just the type of intellectual work that instructors ask students to complete in class, but how they frame, facilitate, and debrief that work (e.g., Hutchison & Hammer, 2010; Tekkumru-Kisa et al., 2021; Tekkumru-Kisa et al., 2022; Tekkumru-Kisa et al., 2023). Though the potential for generative intellectual work is set by the task instructors ask students to complete (e.g., question, problem, case), this potential can be maintained or compromised by what instructors say from the start to the end of the task. The launch of a task frames for students what they are meant to be doing (Jiménez-Aleixandre et al., 2000; Hutchison & Hammer, 2010; Berland et al., 2016; Tekkumru-Kisa et al., 2021). Even small differences in what instructors say at this stage influence college students’ perceptions of the work expected of them, how they engage in the task, and their outcomes (e.g., Turpen & Finkelstein, 2010; Eddy et al., 2015; Knight et al., 2013). While students work on a task, facilitation from the instructional team can maintain opportunities for generative work by asking students questions that elicit explanations with evidence and reasoning (e.g., Knight et al., 2015; Tekkumru-Kisa et al., 2022). However, learning opportunities can be easily compromised at this stage because instructors struggle to refrain from providing their own explanations long enough to request students’ reasoning (e.g., Waugh et al., 2026). Lastly, the debrief of a task can provide an additional opportunity for students to engage in intellectual work if they build on and evaluate the ideas of their peers (Chi & Wylie, 2014; Tekkumru-Kisa et al., 2022). What instructors say can explicitly request reasoning and evaluation from students (e.g., Kranzfelder et al., 2019), but most college STEM instructors rarely ask students to explain their reasoning or evaluate another student’s ideas (Kranzfelder et al., 2019 see Table B in S6 file), regardless of class size (e.g., Alkhouri et al., 2021). Our analysis of instructional practices documented the time available for generative tasks, but not the specifics of how instructors launched, facilitated, and debriefed these intellectual work opportunities. Characterizing how PK results in higher-quality learning experiences requires additional research to consider the full instructional arc of in-class generative work opportunities.

Instructors may also support student learning by strategically engaging students in generative work when it is most advantageous and using passive or active engagement for other learning goals. While experimental work has shown the comparative benefits of each successive ICAP level relative to lower levels (Menekse et al., 2013; Wiggins et al., 2017), these lessons may be overly artificial in their uni-modal nature, whereas authentic lessons engage students in a blend of ICAP levels (Thurn et al., 2023). Lessons with tasks at different ICAP levels may benefit students, as cognitive load theory states that learning is hindered when information or tasks exceed the capacity of a shorter-term working memory (Sweller et al., 2019). Thus, a balance of opportunities to engage in higher levels of ICAP and listening might best support student learning of novel and challenging topics (de Jong et al., 2023), and the most effective sequencing of these opportunities may depend on prior knowledge (e.g. He et al., 2025). Indeed, many high-structure courses that effectively support student learning include important *active* tasks (before or during class) that scaffold more in-depth *generative* activities (Freeman et al., 2011; Wilton et al., 2019). Importantly, interactive tasks, which were essentially absent from the data analyzed in this study, can improve learning over constructive tasks (Wiggins et al., 2017), and therefore should be included in undergraduate life sciences courses. PK about how people learn may shape not only the instructor’s decision to use *generative (constructive* and *interactive)* tasks, but also their ability to apply the appropriate level of learning activity to a stated learning objective. Future work could examine the appropriateness of alignment between learning objectives and the intellectual demand of in-class tasks.

### Are Other Types of Teaching Knowledge Unimportant for Student Learning?

This study examined four types of teaching knowledge and only one predicted student learning gains. The most surprising finding in this study—for those familiar with the broader scholarship about teaching knowledge—is that pedagogical content knowledge (PCK) did not predict student learning gains. This contrasts with a robust body of empirical work at the K12 level demonstrating a positive relationship between PCK and student learning outcomes (e.g., Baumert et al., 2010; Kanter & Konstantopoulos, 2010; Sadler et al., 2013; Keller et al., 2017; Chan et al., 2026). The absence of this relationship in our study is particularly striking given that qualitative research in college settings shows various ways that PCK influences instructional practices in active-learning classes (e.g., Wagner et al., 2007; Speer & Wagner, 2009; Andrews et al., 2019; Waugh et al., 2025), which we would then expect to benefit student learning. Furthermore, misconception-focused instruction, which necessarily requires PCK to design, can improve student learning above and beyond active learning in college biology (Nehm et al., 2022). Thus, our results do not align with multiple independent lines of evidence that point to an important role for PCK in effective college instruction. We discuss a few possible explanations for this.

One possible explanation is that instructors needed more PCK to positively impact student’s deep conceptual learning. Concept inventories consist of multiple-choice questions in which the incorrect answers are written to seem sensible to students who rely on common non-canonical ideas. For example, the wrong answers in CANS questions represent 10-15 different inaccurate ideas about natural selection and mutation. Our rubric awarded the highest score to instructors who shared student-validated ideas about five or more concepts, and instructors rarely expressed more than five ideas. Therefore, the range of PCK participants demonstrated may not have matched the range of difficulties their students faced as they learned natural selection. Follow-up work is needed to investigate the nature and extent of PCK that might support effective teaching in introductory biology.

Another possible explanation is that instructors needed different PCK to positively impact student learning. Instructors might have numerous topic-specific ideas about student thinking and instructional practices but lack the most relevant PCK for teaching the topic. We quantified PCK expansiveness, which is the quantity and diversity of ideas instructors use, and PCK integration, which is the extent to which instructors draw on multiple PCK components for decisions (e.g., PCK about student thinking informs PCK about instructional strategies). These represent two of the three main ways that researchers measure PCK quality (Chan & Yung, 2015; Alonzo & Kim, 2016; Sickel & Friedrichsen, 2018; Chan & Park, 2026). The third is relevance, which is the extent to which an instructor’s PCK deals with core concepts of a topic and encompasses common student ideas and effective strategies for a given topic (Chan & Yung, 2015; Sickel & Friedrichsen, 2018; Chan & Park, 2026). Prior work has been able to evaluate the relevance of instructors’ PCK because the participating teachers taught the same topics to the same standards (e.g., Baumert et al., 2010; Kanter & Konstantopoulos, 2010; Sadler et al., 2013; Keller et al., 2017; Chan et al., 2026). They could therefore assess whether teachers were aware of misconceptions identified through research to be common among students (e.g., Baumert et al., 2010; Sadler et al. 2013; Keller et al., 2017; Chan et al., 2026). In contrast, our participants did not teach standardized objectives, as none have been widely adopted in college biology (see these for resources aimed in this direction: Brownell et al., 2014; Branchaw et al., 2020; Clemmons et al., 2020) and therefore did not necessarily teach the same concepts to the same level when teaching the same topic. As a result, we could not examine PCK relevance across the full dataset.

In lieu of evaluating relevance, we evaluated the degree to which participants’ PCK had been sourced from their students. This is a reasonable proxy for relevance because it requires that instructors learn from actual observations of their own students. However, an instructor could rely on student-validated insights about student thinking about a given topic and be unaware of major conceptual challenges students face in learning that topic, especially if their instruction did not engage students in those challenges. Since concept inventories are specifically designed to engage students in the major conceptual challenges of a topic, lacking the most relevant PCK would undermine an instructor’s ability to foster large student gains on these assessments.

A third possible explanation is that our study design did not capture a wide enough range of instructor’s PCK to be predictive of student learning. We aimed to elicit PCK closely related to teaching by conducting interviews before and after a lesson. The concept inventories encompassed concepts that instructors almost always taught over more than one lesson, so the topical scope of the learning assessment often exceeded that of the lesson used to assess teacher knowledge. This has larger implications for our assessment of PCK than PK because of PCK’s topic-specific nature. If an instructor had more or less robust PCK for concepts taught in the focal lesson than concepts taught in other lessons aligned with the learning assessment, our PCK measurement would over- or underestimate their PCK, respectively, producing an insufficiently reliable quantification.

We caution readers against concluding that PCK does not matter in college biology instruction. Though our findings do not replicate prior work demonstrating this relationship, we contend that there is still good reason to argue that this body of knowledge influences college instruction and therefore student learning, as articulated in the introduction. PCK is especially important when instructors have considerable agency in determining learning objectives and designing lessons and assessments, as is typically true for college faculty. Future research in undergraduate STEM education should carefully consider how college instructors use PCK—using qualitative investigations—and what approaches for measuring PCK can provide valid and reliable inferences for future quantitative studies.

Knowledge about monitoring thinking also failed to predict student learning in this study. We hypothesized that this PK was important for student learning because prior theory and empirical studies of teacher noticing and responsive teaching point to the learning benefits for students when instructors engage in student-thinking-centered instruction (e.g., Carpenter et al., 1989; Santagata & Yeh, 2014; Richards & Robertson, 2016; Gehrtz et al., 2022). This involves attending to student thinking while teaching, interpreting their ideas with an eye toward strengths, and tailoring instruction to respond directly to students’ ideas (Sherin et al., 2011; Scheiner, 2023). This is a process that requires skills and knowledge, and prior work indicated that expert active-learning instructors paid more attention to how instructors monitor and respond to student thinking than novice instructors (Auerbach et al., 2018). We therefore assigned higher scores to instructors who aimed to encounter student thinking in a variety of ways with the goal of understanding rather than evaluating these ideas (see codes and rubric in Tables S3 & S5). Instructors with lower scores accessed student thinking to get a general sense of whether the class was understanding the topic or not. Most (n = 29, 85%) instructors expressed an idea about monitoring detailed student thinking at least once across their interviews (i.e., had a score of 3 or higher, Figure 3). Thus, our sample may lack sufficient variation to detect the role of this body of knowledge in student learning. Alternatively, instructors who expressed intentions to monitor detailed student thinking may face challenges enacting these intentions in the classroom, leading to a disconnect between their knowledge and their practice. The ways in which instructors think about and interact with students’ ideas may be best conceptualized as a process rather than knowledge. We encourage interested readers to learn about the theoretical framework of teacher noticing, including canonical and contemporary works (Jacobs et al., 2010; Sherin et al., 2011; Louie et al., 2021; van Es & Sherin, 2021; Scheiner et al., 2023).

### Active Learning Did Not Predict Student Learning

The fact that active-learning instruction did not predict student learning in this study warrants close attention in the biology education research community. There is good reason to question the claim that active learning is effective, and this study bolsters that argument. Empirical studies have contradictory findings, with smaller-scale studies that intentionally enact active-learning to study its impact showing improvement relative to lecture-dominated alternatives (e.g., Freeman et al., 2007; Deslauriers et al., 2011; Deslauriers et al., 2019), whereas larger-scale studies of active learning as it is used by typical faculty “in the wild” suggest that the full potential of this practice is not often reached (e.g., Andrews et al., 2011). Collectively, this body of research faces a few challenges that have yet to be sufficiently addressed, including lack of a consensus around an active learning definition, research without grounding in theoretical frameworks, and research design features with insufficient internal validity (e.g., Cooper, 2016; Martella et al., 2023; Martella & Schneider, 2024). Our approach aimed to address shortcomings in prior work by using a theoretically grounded operationalization of active learning that contrasted time students had for generative work versus any active learning time. We also documented practices using video and class materials, rather than self-report, and used a fine-scale analysis (15-second time blocks) to precisely document the opportunities students had for intellectual work. The findings are clear: time dedicated to active learning in class did not predict student learning gains in our study, even when we narrowed the definition to only opportunities for generative work.

Based on the currently available evidence, we assert that it is not accurate to simply claim that active learning is effective. Rather, the existing evidence shows that active learning *can* be much more effective than lecture alone (e.g., Deslauriers et al., 2019), though exactly what an instructor needs to do to achieve that is unclear. Current evidence, including these findings, also shows that active learning is commonly implemented in ways that do not result in satisfactory learning gains. Therefore, we should not prescribe active learning as a solution without providing instructors with considerable support to develop key teaching knowledge and skills and equipping them to regularly assess their own effectiveness.

In the field of discipline-based education research, there are many future research directions we can take to generate a stronger evidentiary and theoretical basis for claims about active learning. As described above, one promising avenue of discovery is considering the launch, facilitation, and debrief of active and generative in-class work (Tekkumru Kisa et al., 2023). Additionally, the course climate, created by practices like non-content instructor talk and socioemotional interventions, may need to be welcoming and inclusive for active learning to have the intended impact (e.g., Tanner, 2013; Ballen et al., 2017; Dewsbury & Brame, 2019; Dewsbury et al., 2022; Jackson et al., 2026). Further theoretical development and carefully designed empirical studies are needed to expand our understanding of the specific instructional practices that support student learning, in what circumstances, and for whom.

### Student Learning Gains Were Underwhelming

We further suggest that it may not be reasonable to assume that students are consistently developing deep conceptual knowledge in most undergraduate biology courses. The evidence instead indicates that the extent and depth of learning can vary substantially across courses. The courses in which we studied student learning occurred at 30 institutions across the United States, and the instructors invested considerable time in their teaching, as we expect most instructors do. Yet, the average normalized gain was 0.14, with just three courses (8%) achieving gains of 0.3 or higher. In a random sample of 33 introductory biology courses, instructors had students who achieved average normalized gains from –0.05 to 0.69, with an average of 0.26 (Andrews et al., 2011). Using a programmatic assessment tool, Couch et al. (2019)^32^ documented normalized gains of 0.18 across introductory biology course series (i.e., multiple courses) and 0.36 between the start of introductory courses and the end of advanced biology. We suspect that these gains are not what most instructors and degree programs hope to achieve, with students in many courses able to accurately answer just a question or two more on post-tests than pre-tests.

One explanation for the low learning gains measured in this study is that the concept inventories were not adequate measurement tools, but we see compelling evidence to discount this explanation. First, concept inventories are designed specifically to measure what is most challenging about learning a topic and therefore, provide a more meaningful measure of learning that instructor-generated exams, which do not have the benefit of being research-based tools. Second, we controlled for time on topic within our analyses, capturing variation in our sample in how much class time instructors dedicated to the topic(s) covered on the inventory used in their course. Third, learning gains were nearly identical for the CANS and the IMCA. The CANS is narrower in scope, covering just natural selection, and thus can be expected to have close alignment with any course that teaches natural selection (as the courses using that instrument did). The IMCA covers a broader range of topics and thus might be expected to have more misalignment, as a course might not cover every topic on the assessment. The similar average learning gains in courses using these two instruments (Figure 6) undermine the argument that misalignment between course content is the primary cause of low measured gains. Thus, we encourage readers to consider that learning may in fact be quite modest in many of our courses, even in courses with highly dedicated instructors.

We recommend that one important step in better understanding and supporting student learning is cultivating a practice of systematically assessing how much students are learning in our courses. Commonly available metrics, such as course grades, grades on instructor-generated assessments, and course evaluations, rarely provide evidence of student learning. Instead, instructors and undergraduate programs can use research-based assessment tools in a pre/post-test design to measure learning and identify topics and courses that need more attention to support student success. For example, researcher-developed GenBio-MAPS is a programmatic tool for assessing learning of core biology concepts across a 4-year general biology undergraduate degree program (Couch et al., 2019). Researchers developed this tool and others, EcoEvo-MAPS and Phys-MAPS, through a rigorous evidence-based process that used expert feedback to determine the topical foci and cutting-edge psychometric analyses to ensure that the scores produced by the instrument allow for valid and reliable inferences about student learning (e.g., Summers et al., 2018; Couch et al., 2019; Semsar et al., 2019; Smith et al., 2019). Instructors may also find concept inventories useful for assessing learning in their own courses, including those used in this study and others (see Holt et al., 2025 for a list of biology concept inventories). These are not meant to be used as summative assessments, as widespread dissemination can undermine their utility as research tools, but rather as an assessment of learning for the purposes of instructional improvement.

The underwhelming learning gains in the courses we studied should be interpreted as evidence of inadequate systems rather than inadequate instructors. The participants in this study had engaged in extensive teaching professional development (Table S1) and all used strategies besides lecturing in their courses. These participants may very well be more effective than the average introductory biology instructor—and still their students made low or modest gains. Multiple aspects of the system of higher education conspire against teaching effectiveness in introductory courses. These courses tend to be larger than advanced courses; instructors often feel the “tyranny of content” in the form of pressure, internal or external, to cover every topic a student might later encounter; and students’ expectations may not match their experiences in these courses (e.g., Meaders et al., 2019; Petersen et al., 2020; Kara et al., 2021).

In addition to teaching professional opportunities to support the development of key knowledge and a practice of assessing learning to document effectiveness, what assistance do instructors need to improve student learning in their courses? The answer to this question will differ from department to department and instructor to instructor, but common answers might include smaller classes and/or a larger instructional team (e.g., graduate and undergraduate learning assistants) to help facilitate learning and grade high-quality assessments, resources for educational technologies, and mentorship and collaboration around teaching. Lastly, if departmental and institutional leaders expect faculty to prioritize effective teaching, then they must enact organizational practices that can recognize effective, evidence-based teaching and that reward it to the same extent that they reward effective research, with merit raises and prestigious awards and titles (Dennin et al., 2017; Krishnan et al., 2022; Dunbar et al., 2025).

### Limitations

This project was extensive and each aspect has limitations that are important to consider in determining the generalizability and trustworthiness of the findings. First, the sample of instructors in this study are unlikely to be representative of typical introductory biology faculty across the United States and therefore these findings may not be generalizable to this larger population. As described above, the participants agreed to dedicate their time to three types of data collection. On average, they had participated in extensive teaching professional development (Table S1), and about a quarter had published teaching materials and/or discipline-based education research. These experiences may have influenced their teaching, though experience did not correlate with knowledge for the most part (Table S9). Interestingly, our sample may not use more active learning than other faculty. A characterization of our participants’ use of active learning in Jackson, Donham, and Andrews (2026) found similar trends to a larger study by Stains et al. (2018), with about 25% of class time used for active learning.

Second, our characterizations of teaching knowledge are imperfect. Testing hypotheses about the relationship between teaching knowledge and student learning depended on quantifying knowledge. We also aimed to capture knowledge used in the actual work of teaching. Meeting both goals required rich qualitative data collection using interviews and then a numerical reduction of that richness to make comparisons. Important nuance and variation in teaching knowledge was lost in this process. We accepted this compromise for the benefit of hypothesis testing, while recognizing that our statistical modeling cannot recognize all the important details in our participants’ knowledge. As described above, our approach to quantifying PCK may have the most limitations.

Third, our data about instructional practices is incomplete. We video recorded three class periods for most instructors, and these lessons may not represent participants’ instructional practices more broadly. There is undoubtedly sampling error in our characterization of generative and active intellectual work time. Our analyses also did not account for a wider range of practices, including teacher discourse, out-of-class assignments and opportunities, and evaluation practices. We also only considered one component of active learning quality: the nature of the intellectual work required by students. There are other potentially impactful components of quality, to consider, such as the use of evidence-based best practices described in the Practical Observation Rubric To Assess Active Learning (PORTAAL (Eddy et al., 2015). Such fine-grained analysis of multiple components was not feasible in our sample of over 150 class periods alongside other intensive data analyses.

Fourth, our tools for measuring student-level variables also have shortcomings. Most egregiously, we had to set aside close to a third of our data due to the poor psychometric performance of the Genetics Concept Assessment in this student population. Though researchers have used the instrument with students with little or no biology background previously (e.g., Smith et al., 2008; Smith & Knight, 2012), we had to remove numerous items due to poor discrimination and excessive difficulty on the post-test. We recommend that future researchers limit the use of this tool to courses focused on genetics, rather than more general introductory courses that cover genetics alongside other topics. The other concept inventories may also fall short of ideal measurement (see Zuckerman & Sbeglia, 2024 for a critique of the CANS) but were the best available tools at the time that data collection began in 2021. Some courses that we sampled likely had learning objectives better aligned with the concept inventories than others, especially the IMCA, which spans a wider range of topics (e.g., thermodynamics and kinetics, photosynthesis and cellular respiration, DNA replication, see details Table S8). If a course had learning objectives aligned with only some of these topics, then we would expect lower gains. The CANS, in contrast, spans fewer key concepts about variation and natural selection. Despite these differences in scope, learning gains were similar across instruments (Figure 6). Lastly, students completed the post-test after all content in the assessment had been covered in class. Sometimes that occurred shortly after the lessons aligned with the assessment and sometimes it occurred later in the semester. This may introduce some measurement error if students tested with a greater delay retained less conceptual understanding than those tested more immediately.

Lastly, we fit separate hierarchical models to test the relationship between student learning and four types of teaching knowledge. This approach aligned with our goal of characterizing the unique role of each type of knowledge, rather than determining what knowledge might be maximally predictive of student learning. Furthermore, existing theory and evidence is insufficient to hypothesize about how the interactions between these bodies of knowledge relate to student learning gains. Nonetheless, fitting multiple models increases the chance of finding a significant result due simply to random chance. We look forward to future work that can use more sophisticated analyses to test how PK and PCK may support each other and contribute to student learning.

## CONCLUDING IMPLICATIONS

The most significant contribution of this work is evidence that pedagogical knowledge about how people learn predicts student learning gains. The most consequential implication that follows from this finding is that faculty need and deserve opportunities, accountability, and incentive to develop this teaching knowledge prior to and after they become faculty. As higher education faces greater scrutiny, we can demonstrate our deeply held commitments to student success by ensuring that faculty are equally prepared for, mentored in, and rewarded for all their job responsibilities.

## Supporting information

All supplemental materials

## ACKNOWLEDGEMENTS

First and foremost, we extend heartfelt and tremendous gratitude to the participants in this study, including the instructors, who generously shared their time and opened their classrooms to our data collection, and the videographers who filmed lessons. We equally thank the students who took the time to answer challenging questions about biology, twice, for less credit than they deserved. This project occurred over seven years and involved a skilled and adept team of undergraduate researchers, including Ashley Bedell, Esha Mohnalkar, Michella Obialor, Aman Patel, Bryn Robinson, Oluwafeyisayo Romiluyi, Lauren Smallwood, and Katia Uriostegui-Santos. We also thank Dr. Katie Green, who was instrumental in pilot data collection, developing the extensive protocols, codebooks, and rubrics for this work. The conception of this work was influenced by consequential conversations with Drs. Julie Stanton and Jenn Thompson, in our early days of figuring out how to be faculty, and Dr. Stanton provided crucial feedback that helped improve the clarity and impact of this paper. We thank two anonymous reviewers and the editor for feedback that improved this manuscript. Support for this work was provided by the National Science Foundation’s Improving Undergraduate STEM (IUSE) & ECR program under award No. 1845886. Any opinions, findings, and conclusions or recommendations expressed in this material are those of the authors and do not necessarily reflect the views of the National Science Foundation.

## Footnotes

1 These papers refer to ideas about how people learn as beliefs or conceptions, rather than knowledge. However, the content of the ideas largely overlaps with pedagogical knowledge of how people learn and none of the papers explain how the construct that they studied differs from pedagogical knowledge. We argue that these ideas are best conceptualized as knowledge, in recognition of the fact that teaching is an intellectual endeavor for which one can build expertise through experience and formal training. In contrast, beliefs are often conceptualized as less mutable and more experiential.

2 Chan et al. (2026) studied teacher noticing. However, the rubric used to score teacher noticing (see Appendix 4) focuses extensively on PCK. It assigns high scores to teachers who can identify students’ topic-specific misconceptions in videos, propose reasons for student difficulties, and propose topic-specific activities, representations, and materials in response to the ideas students shared. Therefore, we contend that this work studies the application of PCK in the act of teacher noticing and provides robust evidence of how this positively influences student learning.

32 Couch et al. (2019) report that median scores at the beginning and end of the introductory course sequence were 61% and 68%, respectively, and the median at the end of advanced courses was 75%. Though normalized gain uses means, we treated the mean and median as equivalent and calculated normalized gains as (68-61)/(100-61) = 0.18 for the introductory course sequence and (75 – 61)/(100-61) = 0.36 (n = 11 institutions) across the biology curriculum. These represent learning of a much larger range of topics than the focused concept inventories we used and come from a cross-sectional rather than longitudinal design.

## Notes

### Competing Interest Statement

The authors have declared no competing interest.

