## Supplementary material for "Pedagogical knowledge about how people learn predicts student learning gains in introductory biology, and active learning does not": All supplemental materials

**for**


#### TABLE OF CONTENTS



- Appendices ... 2
  - Appendix A. Instructor Survey ... 2
  - Appendix B. Student Survey ... 5
  - Appendix C. Instructor Pre-Lesson Interview Protocol ... 7
  - Appendix D. Instructor Post-Lesson Interview Protocol, with video clip selection criteria ... 8
- Supplemental Tables ... 12
  - Table S1. Instructor and institution characteristics for the full and subsample. ... 12
  - Table S2. Self-reported racial/ethnic identities of students ... 13
  - Table S3. Qualitative codebook. ... 14
  - Table S4. Pedagogical knowledge of how people learn rubric**.** ... 18
  - Table S5. Pedagogical knowledge of monitoring thinking rubric. ... 18
  - Table S6. Pedagogical content knowledge about student thinking rubric. ... 19
  - Table S7. Pedagogical content knowledge about instructional strategies rubric. ... 20
  - Table S8. Modifications made to concept inventories, at which stage, and rationale. ... 21
  - Table S9. Results of statistical tests of the relationships between teaching knowledge and instructors’ prior experiences (n = 57). ... 22
  - Table S10. Correlations among types of teaching knowledge (n = 57). ... 22
  - Table S11. Descriptive statistics of learning gains, measured as normalized gains per course. ... 23
  - Table S12. Regression output for hierarchical models examining the relationship between **PK about how people learn** and normalized learning gains, with and without instructional practices as a mediating variable. ... 23
  - Table S13. Regression output for hierarchical models examining the relationship between **PK about monitoring thinking** and normalized learning gains. ... 25
  - Table S14. Regression output for hierarchical models examining the relationship between **PCK about student thinking** and normalized learning gains. ... 25
  - Table S15. Regression output for hierarchical models examining the relationship between **PCK about instructional strategies** and normalized learning gains. ... 26
  - Table S16. Regression output for hierarchical models examining the relationship between **generative active learning** and normalized learning gains. ... 27
  - Table S17. Regression output for hierarchical models examining the relationship between **all active learning** and normalized learning gains. ... 28

### Appendices

#### Appendix A. Instructor Survey

**What percentage** of your position is formally dedicated to undergraduate teaching?

0 10 20 30 40 50 60 70 80 90 100

| | |
|---|---|
| Percentage dedicated to teaching () | 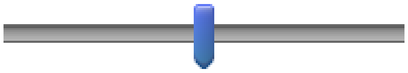 |

To the best of your knowledge, **how many terms** have you taught college biology courses (excluding any semesters you taught as a graduate student)?

0 5 10 15 20 25 30 35 40 45 50 55 60 65 70

| | |
|---|---|
| Terms teaching college biology courses () | 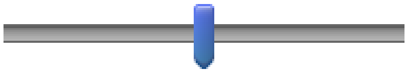 |

Have you engaged in the following professional activities? **Please select ALL that apply.**

- *Participated* in 40+ hours of teaching professional development, such as teaching workshops/seminars, graduate-level courses in teaching and learning, etc.
- *Led* teaching professional development, such as teaching workshops/seminars, graduate-level courses in teaching and learning, etc.
- Participated in formal teaching mentorship as a *mentee*
- Participated in formal teaching mentorship as a *mentor*
- Published peer-reviewed DBER
- Published biology course materials or lessons
- Had formal training in education research (not teaching) as a graduate student, postdoc, or faculty member
- Had formal training in teaching as a graduate student or postdoc
- Conducted or been trained to conduct classroom observations using a published protocol, such as RTOP, COPUS, CDOP, EQUIP, or PORTAAL
- None of the above

**Please answer the following question about the course (and section) in which we collected data this semester.**

What was the approximate final enrollment?

Were peer learning assistants (e.g., undergraduate teaching assistants) present in the lecture portion of the course?

- Yes
- No

If yes, how many peer learning assistants regularly attended the course?

About how much class time (in minutes) would you estimate that you spent on these topics this semester? Complete only the questions that apply to your course. Please <u>exclude</u> time spent in labs.

| | Minutes of class time |
| --- | --- |
| **Minutes spent on genetics**, specifically: basic genetic facts; information flow from DNA to RNA to protein; linkage (sex linkage and gene linkage); nature of mutations, their effects, and their inheritance; process of meiosis and its effects; patterns of inheritance | |
| **Minutes spent on introductory molecular & cell biology.** specifically: hydrophobic effect; thermodynamics and kinetics; selective permeability of lipid bilayers; photosynthesis and cellular respiration; DNA replication; gene expression (transcription & translation) | |
| **Minutes spent on natural selection**. specifically: fundamentals of evolution by natural selection; random mutations as a source of new traits; sources of phenotypic variation in populations; role of differential survival & reproduction in selection; basic inheritance (offspring inherit alleles from parents) | |

**For the next two questions, please consider only the parts of the course that were focused on the same content as the target class.** For each participant, this will be content focused on one of the following: natural selection OR genetics OR introductory molecular & cell biology.

Please estimate what fraction of a class period you spent lecturing.

- 0-20%
- 20-40%
- 40-60%
- 60-80%
- 80-100%

Please estimate the average number of times per class period that you…
**including -1 helps us confirm that items are not skipped*

| | -1 0 1 2 3 4 5 6 7 8 9 10 11 12 13 14 15 |
| ---: | --- |
| Answer students' questions | 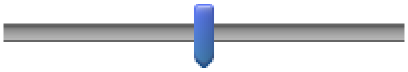 |
| Ask students to work in small groups to answer a question | 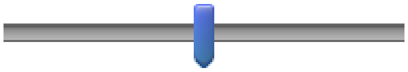 |
| Ask students to work individually to answer a question | 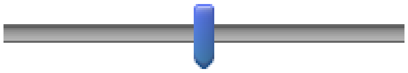 |
| Consider results from clicker questions (or other audience response system) | 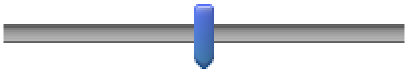 |
| Deliberately listen to and/or talk to students who are working in small groups | 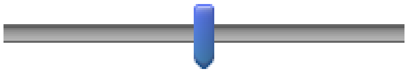 |
| Ask students a question that specifically targets a common misconception | 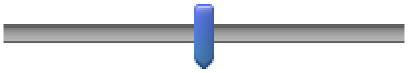 |

How are the teaching approaches that you used in the filmed class periods similar and different from other class periods in the course? *For example, maybe the filmed lessons had fewer clicker questions that you use in a typical lesson, or maybe you used a case study in a filmed lesson and that only happens twice in a semester.*

With which gender(s) do you most identify? Check all that apply.

- Woman
- Man
- Transgender
- Non-Binary
- Decline to State
- Prefer to self-describe ____________________

\With which ethnicity do you most identify? Check all that apply.

- African American/Black
- African
- Asian: Chinese
- Asian: Indian
- Asian: Japanese
- Asian: Korean
- Asian: Vietnamese
- Filipinx
- Latinx: Chicanx/Mexican
- Latinx: Central American
- Latinx: South American
- Native American
- Pacific Islander
- White: European
- White: Middle Eastern
- White: North African
- Decline to State
- Prefer to self-describe ____________________

### Appendix B. Student Survey

**This does not include concept inventory questions, which can be found in the papers describing them.*

**Please indicate how true each statement is for you.** Please answer about the course in which you learned about this survey. These data will not be shared with your teacher.

Scale with 7 options with endpoints labeled: “Not at all true” and “Very true”

If I miss a class, I know students who I could get the notes from

I discuss events which happen outside of class with my classmates

I have developed personal relationships with other students in the class

I feel comfortable volunteering ideas or opinions in class

I feel comfortable asking a question in class

I feel comfortable seeking help from my teacher before or after class

I feel comfortable asking my teacher for help if I do not understand course-related material

I feel comfortable asking my teacher for help with a personal problem

To what extent do you intend to pursue a biology-related career?
Scale with 10 options with endpoints labeled “Definitely will not” and “Definitely will”

What degrees are you most likely to pursue? Choose all that apply.

- Associate's degree or certificate
- Bachelor's degree **in biology**
- Bachelor's degree **in field other than biology**
- Graduate or professional school **related to biology** (e.g., Master's, PhD, MD, DDS, DVM)
- Graduate or professional school **in field other than biology** (e.g., Master's, PhD, EdD, JD)

Please report your cumulative GPA (grade point average) for high school and college.
For high school GPA, select "4.0" if you earned higher than a 4.0
For college GPA, select "Not applicable" if this is your first semester of college.

Not Applicable

1 1.25 1.5 1.75 2.0 2.25 2.5 2.75 3 3.25 3.5 3.75 4

| | |
|---:|---|
| High school GPA | 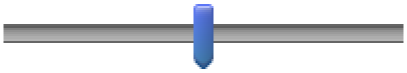 |
| Current college GPA | 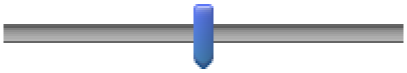 |

Which of the following best describes your proficiency in biology?

- Novice
- Competent
- Proficient

What is the highest level of education your **parent(s)/guardian(s)** completed?

| | High School/GED | Associate's Degree or certificate (2 years) | Bachelor's degree (4 years) | Master's Degree | PhD or EdD | Other professional degree (JD, DDS, MD, etc.) |
|---|---|---|---|---|---|---|
| Parent/Guardian 1 | | | | | | |
| Parent/Guardian 2 (if not applicable, leave blank) | | | | | | |

With which gender(s) do you most identify? Check all that apply.

- Woman
- Man
- Transgender
- Non-Binary
- Decline to State
- Prefer to self-describe ____________________

\With which ethnicity do you most identify? Check all that apply.

- African American/Black
- African
- Asian: Chinese
- Asian: Indian
- Asian: Japanese
- Asian: Korean
- Asian: Vietnamese
- Filipinx
- Latinx: Chicanx/Mexican
- Latinx: Central American
- Latinx: South American
- Native American
- Pacific Islander
- White: European
- White: Middle Eastern

- White: North African
- Decline to State
- Prefer to self-describe ______________________________________________

### Appendix C. Instructor Pre-Lesson Interview Protocol

<u>Details about this protocol:</u>
*The questions are labeled with the type of knowledge they were designed to elicit.*
*PCK-ST = pedagogical content knowledge about student thinking*
*PCK-IS = pedagogical content knowledge about instructional strategies*
*PK-HPL = pedagogical knowledge about how people learn*
*PK-MT = pedagogical knowledge about monitoring thinking*

*Brackets indicate places where the interviewer used information specific to the participant and the lesson materials they shared prior to the interview.*

*Numbered questions were asked of all participants and lettered questions and prompts below were used as follow-up when the participant had not already included those ideas in their initial response.*

<u>Protocol</u>
This is an interview with_____________ who consents to being audio-recorded.

The goal of this interview is to get a read on how you are **thinking** about the lesson we are going to film. There are no right or wrong answers to the questions I’m going to ask. I want to hear everything that comes to mind so I can understand the **inner workings of your teaching**. Feel free to ask questions at any time.

Establish learning objectives. Ideally, state the learning objectives that are shown in class materials. If not stated in class materials, ask what goals/learning objectives do you have for students in this class session?

1. Students can have productive and unproductive ideas about a topic. What ideas about [this topic] do students bring to this lesson? (PCK-ST)
   a. Why do you think students have those ideas?
   b. What makes you think that?

2. You’ve told me about [describe what they said about student thinking]. How does that influence your instruction? (PCK-IS)

3. What concepts and tasks do you expect students to have difficulties within this lesson, and why? (PCK-ST)
   a. PROBE to cover all or most objectives/topics.
   b. PROBE to reach a point where they say “I don’t know.”
   c. What makes you anticipate these particular difficulties?

4. You talked about some of the difficulties you anticipate in this class. How does this particular lesson help students overcome the difficulties you anticipate? (PCK-IS)

5. Class seems to be structured as [describe specific instructional strategy]. Talk to me about the rationale behind this approach. (PK-HPL)

6. Talk to me about how or why [specific instructional strategy] helps students learn. (PK-HPL)
   a. Make sure to ask “why” or “how” until you understand their thinking about how students learn.

7. How do you communicate to students why you are asking them to [describe instructional strategy] during class? (PK-HPL)

8. In what way is this [question/activity/discussions] particularly useful in helping students learn [specific topic]? (PCK-IS)

9. How do you know whether students understand or if they’re confused about this topic during class? (PK-MT)
   a. Why is that [approach they use to monitor student thinking] useful?
   b. Why is it important to you to [approach they use to monitor student thinking]?

10. How do you hold students accountable for the work they do in class?

1. Do you use specific strategies during class to encourage students to work?

12. Why is doing [ways they hold students accountable] important?

13. How long have you been teaching this lesson as you plan to teach it this time?

14. What else do you think I should know about this class period?

I’m excited for the chance to observe your class. It was great to get the chance to hear the thinking behind the class period. I appreciate how much detail you were able to give as you thought about the class.

### Appendix D. Instructor Post-Lesson Interview Protocol, with video clip selection criteria

| **Video clip selection for stimulated recall** |
| --- |
| **Guidelines for choosing videos. Keep two things in mind while choosing clips: the criteria below AND the list of required questions. For these criteria,** meet criteria 1 first, then consider criteria 2 & 3 (which do not have to be met). |

| |
| --- |
| 1. Choose **at least 3** clips where the **instructor gets access to student thinking** by (in order of priority) talking to students, seeing student work (including clicker questions), and hearing student questions.<br>a. Prioritize clips that show students working on challenging, generative work.<br>b. If available, contrast that with clips where the work they are doing is more recall or simple application.<br>c. Choose clips that show a diversity of how the instructor responds to student thinking, including (in order of priority) asking prompting questions, explaining, providing info. |
| 2. Choose moments where the instructor is thinking on their feet, including making decisions to change the instructional plan AND responding to student thinking (this will often overlap with criteria 1). |
| 3. Choose moments when the instructor appears to be holding students accountable in a way that was NOT discussed in the pre-instruction interview. |

#### Details about this protocol:

*The questions are labeled with the type of knowledge they were designed to elicit.*
*PCK-ST = pedagogical content knowledge about student thinking*
*PCK-IS = pedagogical content knowledge about instructional strategies*
*PK-HPL = pedagogical knowledge about how people learn*
*PK-MT = pedagogical knowledge about monitoring thinking*

*Brackets indicate places where the interviewer used information specific to the participant and the lesson materials they shared prior to the interview.*

*Since the content of the video clips varied based on the instructor’s lesson, the same set of questions could not be asked in every interview. Instead, we drew from the same pool of questions designed to elicit pedagogical knowledge and pedagogical content knowledge.*

#### Protocol

Start by asking if they have any questions about the consent form AND get signatures.

Today we are talking about the class period where you [remind them what happened in the lesson]. We’re not evaluating your teaching. We’re aiming to understand the thinking that goes into your teaching.

1. We’re going to watch some clips from that class period, but before we do that I would like to hear your big picture thoughts about that class period.
   a. ASK follow-up to understand their thinking about what they say.

Now we are going to watch [# of clips] short clips from your class, one at a time. I want to know everything you were thinking as you were teaching. Just say anything and everything that comes to mind. I want to hear your running commentary of what you were thinking in the moment in class. I’ll start the video and you can ask me to stop at any time. Or, as soon as you start talking, I will stop the video so you have a chance to tell me exactly what you’re thinking.

Possible additional prompts to say the same thing in different ways for different clips (to minimize redundancy):

- Try to get back in the headspace of this moment. What were you thinking?

- As a reminder, I want to hear everything you can remember thinking during this time in class.
- I would love to hear a running commentary of what you were thinking during this clip.
- What else can you recall thinking during that clip?

Before you play a clip, briefly describe the context in which the clip is taking place. For example, “This was the second clicker question you asked in the lesson.” OR “This is when students are working on the back side of the worksheet.” OR “Just before this clip, you had given students a minute to think with their neighbor about biodiversity.”

#### Use the following to build the clip-specific part of the protocol

These questions aim to elicit pedagogical knowledge. Ask each one at least once, unless there is no moment in the entire class that would allow you to ask it. **ASK 9 minimum, including asking each question at least once (note that some questions have a necessary ‘why’ or ‘how’ follow up)**

1. What are you trying to achieve as you interact with students in this moment? (PK-HPL)
2. In this moment, what were you thinking about your role in this interaction with this student? (PK-HPL & PK-MT) Why is that role important?
3. Tell me what you are thinking as you interact with this student. (PK-HPL and/or PCK-ST/IS)
4. In what way is this [general instructional strategy, such as think pair share, case study, worksheet activity] helpful for student learning? (PK-HPL)
5. What are you thinking about as you circulate the room? (PK-MT)
6. What are you paying attention to in order to know if students are achieving the learning objectives? (PK-MT)
7. What are you thinking as you view students’ work/see responses to clicker questions in this clip? (PK-MT and/or PCK-ST)

These questions aim to elicit pedagogical content knowledge. They need to be asked about specific learning objectives or topics OR about specific questions posed to students/examples given. **ASK 7 minimum, including asking each question at least once.**

1. Can you walk me through what you were thinking about this student’s reasoning [about topic/question just shown in clip]? (PCK-ST)
2. What were you thinking at this moment about whether students are [getting topic X/achieving the learning objective]? How did you know that? (PCK-ST)
3. What were students easily understanding [specific topic] and where were they struggling at this point in the lesson? How did you know that? (PCK-ST)
4. How did the ideas you heard/work you saw from this student about [specific topic] influence your next teaching move? (PCK-IS)
5. In what way is this [specific question or task] particularly useful in helping students learn [specific topic]? (PCK-IS)

#### Additional questions. Ask these for EACH video clip that includes these things:

IF they are prompting/probing/cueing student thinking to the WHOLE class:

- Tell me about what you were thinking as you were giving students instructions here. (PK-HPL)

IF they facilitate a class discussion:

- What were you thinking as you facilitated this class discussion/posed questions to the class? (PK-HPL)

IF they are hearing from a lot of students:

- What are you hearing from students that you expected and what was more of a surprise? (PCK-ST)

IF they did something that seemed like a real-time decision that you suspect is related to one of the types of knowledge,

- You seemed to make a decision here. What were you thinking?

#### Wrap-up reflections

1. Did anything unanticipated or unplanned occur in this class period?
2. What new understanding of student thinking do you have, if any, after teaching this class? If there is new understanding, what changes do you think that might lead you to make in the future?
3. What would you like to change the next time you teach this topic? Why?
4. What do you think worked well to teach [topic] that you will keep next time? Why do you think that worked well?
5. Is there anything else you’d like to add?

### Supplemental Tables

#### Table S1. Instructor and institution characteristics for the full and subsample.

We have data about teaching knowledge for the full sample (n = 57) and student learning data for the subsample (n = 34).

| | Full sample | Sub-sample |
| --- | --- | --- |
| Institutions, Count (% of institutions) | | |
| Total | 44 | 30 |
| Public (%) | 37 (84%) | 24 (80%) |
| Private (%) | 7 (16%) | 6 (20%) |
| Research 1: Very high research activity (%) | 25 (57%) | 18 (60%) |
| Research 2: High research activity (%) | 14 (32%) | 9 (30%) |
| Research college and university (%) | 5 (11%) | 3 (10%) |
| Minority-Serving (%) | 13 (30%) | 8 (27%) |
| States represented (% of 50) | 20 (40%) | 17 (34%) |
| Course details | | |
| Mean class size (SD) | 164 (97) | 183 (99) |
| Used peer learning assistants (%) | 38 (67%) | 22 (65%) |
| Proportion of class time for generative work (SD)[1] | 0.13 (0.10) | 0.13 (0.09) |
| Proportion of class time for generative + active work (SD) [1] | 0.26 (0.15) | 0.24 (0.12) |
| Instructor Identities, Count (% of instructors) | | |
| Female | 36 (63%) | 22 (65%) |
| Male | 21 (37%) | 12 (35%) |
| White: European[2] | 50 (88%) | 34 (100%) |
| White: Middle Eastern | 1 (2%) | 1 (3%) |
| Latiné[3]: South American | 3 (5%) | 2 (6%) |
| Latiné: Chicanx/Mexican | 2 (3.5%) | 0 (0%) |
| Asian: Indian | 2 (3.5%) | 1 (3%) |
| Asian: Korean | 1 (2%) | 0 (0%) |
| Asian: Chinese | 3 (5%) | 1 (3%) |
| African American/Black | 1 (2%) | 0 (0%) |
| Self-describe: Jewish | 1 (2%) | 1 (3%) |
| Decline to state | 1 (2%) | 0 (0%) |
| Instructor Experiences | | |
| Mean terms of teaching college biology (SD) | 27 (19) | 27 (19) |
| Percentage of formal position dedicated to teaching (SD) | 73 (23) | 73 (24) |
| *Participated* in 40+ hours of teaching professional development, such as teaching workshops/seminars, graduate-level courses in teaching and learning, etc. | 48 (84%) | 27 (79%) |
| *Led* teaching professional development, such as teaching workshops/seminars, graduate-level courses in teaching and learning, etc. | 34 (60%) | 19 (56%) |
| Participated in formal teaching mentorship as a *mentee* | 23 (40%) | 13 (38%) |
| Participated in formal teaching mentorship as a *mentor* | 22 (39%) | 10 (29%) |

| | | |
|---|---|---|
| Published peer-reviewed DBER | 14 (24.6%) | 8 (24%) |
| Published biology course materials or lessons | 15 (26%) | 9 (26%) |
| Had formal training in teaching as a graduate student or postdoc | 21 (37%) | 15 (44%) |

[1]Full sample N = 55 and sub-sample N = 33 due to missing data about instructional practices.

[2]Numbers for self-reported race/ethnicity add to more than the total number of instructors because instructors identified with more than one.

[3]The survey participants used the term Latinx rather than Latiné. However, we have since been convinced that “Latiné” is a more appropriate term, as it is gender neutral and respects the linguistic structures of Spanish. For more discussion of this topic, see: Villanueva Alarcón, I., Mejia, J. A., Mejia, J., & Revelo, R. (2022). Latiné, Latinx, Latina, Latino, or Hispanic: Problematizing terms often used in engineering education. Journal of Engineering Education, 111(4), 735-739. https://doi.org/10.1002/jee.20486

#### Table S2. Self-reported racial/ethnic identities of students

Ordered from most to least frequent (N = 2,585). Students could select all from a list of 16 identities (see Appendix B for the options) or self-describe.

| Self-reported Identity | Count (% of total) |
|---|---|
| White[1] (European, North African) | 1,437 (56%)[2] |
| Latiné[3] (Central American, Chicanx/Mexican, South American) Self-describe (Caribbean, Hispanic, Ambiguous LatinX, Guyanese) | 439 (17%) |
| Asian (Chinese, Indian, Japanese, Korean) | 362 (14%) |
| African American/Black, African | 217 (8%) |
| Asian (Vietnamese), Filipinx, Pacific Islander, Self-describe (Taiwanese, Hmong, Indonesian, Cambodian, Laotian, Thai, Burmese, Pakistani, Nepal, Sri Lankan, Bangladeshi, Bengali, Mongolian) | 185 (7%) |
| Middle Eastern | 130 (5%) |
| Self-describe: Jewish, Slavic, Armenian, Mediterranean, Ambiguous Asian, Singaporian, and decline to state | 75 (3%) |
| Native American | 50 (2%) |

[1]Participants saw the word outside the parenthetical and one of the words in parentheses when they selected identities (see Appendix B).

[2]Numbers for self-reported race/ethnicity add to more than the total number of student because 277 students selected more than one racial/ethnic identity.

[3]The survey participants used the term Latinx rather than Latiné. However, we have since been convinced that “Latiné” is a more appropriate term, as it is gender neutral and respects the linguistic structures of Spanish. For more discussion of this topic, see: Villanueva Alarcón, I., Mejia, J. A., Mejia, J., & Revelo, R. (2022). Latiné, Latinx, Latina, Latino, or Hispanic: Problematizing terms often used in engineering education. Journal of Engineering Education, 111(4), 735-739. https://doi.org/10.1002/jee.20486

#### Table S3. Qualitative codebook.

Using a collaborative and iterative qualitative content analysis and relevant theory, we developed this codebook. Titles in blue rows indicate the type of knowledge captured by those codes.

| Code Name | Description |
| --- | --- |
| **Pedagogical knowledge about how people learn** | |
| These capture instructor knowledge about how people learn that is generalizable beyond one topic. Some of these ideas align well with the ICAP framework (Chi & Wylie, 2014), which contrasts passive, active, constructive, and interactive cognitive engagement of students. Keep in mind that “generative” cognitive engagement encompasses both constructive and interactive cognitive engagement. | |
| Breaking up lecture | Captures instances where an instructor explains that they are trying to move beyond traditional lecture in relation to cognitive engagement. Mostly commonly, these quotes discuss trying to go beyond/replace/avoid recall, memorization, algorithmic problem-solving, or lecture. They may talk about breaking up lectures. These ideas tend to be vague and may largely reflect a desire to move beyond passive cognitive engagement. These ideas represent the potential for a shift in thinking about what sort of student and teacher activity promotes learning. |
| Peer-to-peer learning | Captures evidence that instructors think that students learn from getting the chance to hear ideas or a diversity of ideas in groups. The instructor might state that this improves student learning explicitly or they might discuss something vaguer. These sometimes vaguely refer to feedback but it’s not clear if the students get feedback just by listening to the ideas of others or if they directly provide each other with feedback. It’s not clear from these quotes if the instructor is thinking about anything beyond listening and maybe talking. Sometimes, the instructor emphasizes the “strength in numbers” advantage of group work in which each group has an increased likelihood of arriving at a correct answer compared to any individual student. |
| Struggle makes it stick | Captures evidence that the instructor thinks that a task helps students learn because students get it wrong or struggle, but the instructor offers limited or no reasoning about why mistakes and struggle are helpful. The instructor may explain that struggling helps students because they will remember better things they got wrong, or they will pay more attention after they get something wrong. Instructor may contrast struggling with just listening or writing things down, or contrast struggling with seeing a problem solved. They may also discuss the importance of students getting an answer wrong so that they are primed to learn about it. If an instructor’s rationale is that struggle helps students because they realize what they do and do not understand, that should be coded as *generative work as a mirror* instead. |
| Application and practice | Captures evidence that the instructor’s rationale for using tasks (questions, problems, cases, etc.) that ask students to apply concepts or definitions, practice using concepts and definitions, using or doing something with particular knowledge or understanding. They may describe this as applying to new scenarios, but a “new scenario” is not necessary to earn this code. These quotes generally align with students doing generative work. Use this code only for instances when the instructor does not clearly describe the students having to explain their understanding in some way (explaining, drawing, creating a model). This code needs to include some thought towards what students will have to do. Participants need to go beyond just naming the task. |
| To explain is to learn | Captures evidence that the instructor’s rationale for using tasks (questions, problems, cases, etc.) that ask students to explain, externalize, or represent their understanding (and maybe reasoning) in some way to the outside world. This may involve students explaining their thinking verbally or in writing, drawing, etc. This would include interactive generative work (no separate code because it is so rare). These quotes align with students doing generative work. This excludes things like brainstorming ideas or |

| | |
|---|---|
| | making guesses. Answering a clicker question or other close-ended question is not sufficient. It isn’t necessary that the instructor is there to see or hear the explanations students are giving. This code needs to include some thought towards what students will have to do. Participants need to go beyond just naming the task. |
| Generative work as a mirror | Captures evidence that the instructor thinks that the generative work that they ask students to do allows the students to recognize what they do and/or do not know. This might include students realizing that they have a misconception. The instructors think that students will have these realizations when they must complete a task and cannot quite do it or get it wrong. These quotes reveal what the instructor thinks about how students learn but they may or may not explicitly refer to learning, mastery, understanding. This code includes either/or intentions for students to learn in-the-moment as well as prompting them to study certain things after the lesson. These ideas look different when discussed in the context of clicker questions that lack discussion. |
| Refraining from explaining | Captures evidence that the instructor’s knowledge for facilitating active learning involves deliberately and strategically acting with the goal of students doing generative work. These instructors are aiming to prompt students to be generative, such as asking students to provide a rationale, explanation, or to elaborate on their thinking. This knowledge relates to instances where the instructor is talking to small groups or the whole class, while they are working in class, with the goal of helping students be responsible for doing the cognitive work. Their practices may include deliberately not giving students answers, answering a question with a question, walking away before students have the full answer, specifically asking for reasoning, showing restraint in the face of inaccurate student answers. In an instance of this knowledge, the instructor is not aiming to be the main source of information when facilitating group work. These actions are more likely to be dynamic, in-the-moment decisions made by the instructor in response to students’ reasoning or other evidence of their cognitive engagement. |
| **Pedagogical knowledge about monitoring thinking** | |
| The monitoring thinking codes capture evidence of instructor knowledge related to monitoring students’ thinking during class. This knowledge is generalizable beyond one topic. It deals the goals/intentions instructors have related to monitoring student thinking, and/or the outcomes that result from monitoring student thinking. These codes may apply to attempts to monitor thinking during class (with individuals, groups, or the whole class), before class, or on homework and assessments after class, though in-class is most common in these data. | |
| Monitoring detailed thinking | This code captures evidence that an instructor is monitoring detailed student thinking to learn what students know and/or what is difficult for them. Instructors may aim to learn the diversity of students' ideas. An instructor exhibiting this knowledge is aiming to answer questions like: (a) what do they remember from a prior class or the reading?, (b) what kinds of answers are they giving to a question? (c) what is hard for students?, (d) what misconceptions do they have?, (e) where they are stuck?. **Instructors go beyond checking for accuracy and display an interest in/intention toward learning about the content of student thinking**. This would not be possible with non-verbal clues, clicker questions, or Zoom chat questions answered in a few words, but could come from eavesdropping, talking to small groups, homework, exams.<br><br>Some of these quotes will have evidence of getting it or not. This code system has a hierarchy and the highest-level code evident in one quote is applied. In the post this might show up as the instructor sharing the details they learned about student thinking, it may not be clear what action was taken to gain this information. |
| Getting it or not | This code captures two types of thinking related to monitoring student thinking: (1) evidence that an instructor is monitoring student thinking to gauge whether students were getting it or not. An instructor exhibiting this knowledge is aiming to answer questions like: (a) are they achieving my objectives? or (b) do they understand the content, topic, question? OR (2) cases where an instructor is discussing students’ misconceptions or difficulties but only with information about the frequency of particular answers, rather than more detailed information about student thinking. |

| | |
|---|---|
| | In these instances, instructors are making an evaluation of where student(s) understanding is, rather than focusing on details about the content of student thinking. The student thinking being evaluated could come from almost any instructional practice. |
| **Pedagogical content knowledge about student thinking** | |
| This set of codes capture evidence of instructors’ topic-specific awareness of students’ prior knowledge about a topic, common conceptual difficulties, common inaccurate ideas, and how thinking about a topic is likely to change with instruction. In transcripts, this may look like: (1) diagnosing an issue with student thinking, (2) discussing how students typically respond to questions, scenarios, (3) interpretations of typical student thinking, (4) evaluating if their instructional representations made sense to the students, or (5) speaking from the perspective of students. Be wary of cases where the instructors may be talking us through their own thinking about a topic and not the thinking that they believe a student is moving through, as this represents their content knowledge rather than their PCK. | |
| Student validated | Captures ideas about student thinking that are sourced directly from their students, comparable students, or research about students’ thinking about a specific topic. Students may have provided this information knowingly or unknowingly through asking questions of the instructor, responding to exams and activities, and any other student-generated product. |
| Lacking evidence from students | This captures ideas about student thinking without any indication that the ideas the instructor has are grounded in actual experience with or evidence from students. This includes instances when an instructor is making assumptions about what students know or will find difficult based on the instructor’s own thinking, experiences as a learner, or perceptions of the general public. |
| **Pedagogical content knowledge about instructional strategies** | |
| This set of codes captures evidence of the knowledge that instructors are using in making decisions about what strategies to use to teach a specific topic in biology. Strategies may include specific examples they use, analogies, questions, problems, cases, visual representations, explanations, and real-time in class utterances and actions. Often, it is useful to think of evidence of KIS as evidence of an instructor’s rationale for any decision they make for the purposes of teaching a specific topic to a specific group of students. We use a liberal definition of what constitutes a “decision.” An instructor’s discussion of the existence of a practice (analogy, question, etc.) without evidence of their reasoning for this practice should not receive these codes. | |
| Tailored | Captures evidence of KIS that is specifically linked to KST. In this type of KIS, instructors give reasoning for their instructional decision that relies on specific insights or knowledge about how and/or why students encounter difficulties with a topic. Put another way, the instructor’s KST is often inherent to and embedded in their rationale for the design of the instructional strategy. This goes beyond an understanding that students struggle with a particular area of content. Instructors may favorably discuss instructional strategies that force students to confront nuances of the content where students typically go wrong and opt for representations that clarify components of the content that students typically find unclear. In this way, instructors use their KST to inform their instructional decisions, and this means that these two codes (KST & KIS) often occur next to one another or overlap in interviews. |
| Broad strokes | Captures evidence of KIS that is broadly or vaguely linked to their knowledge of student thinking. In this type of KIS, instructors are drawing on PCK about student thinking, but a shallow level of KST. Most commonly, they know THAT something is difficult for students but not why. This code is for instances where an instructor is clearly making an instruction decision while considering a particular student difficulty in mind, but the decision is not particularly responsive to the specifics of the student difficulty. Therefore, their instructional strategy targets a difficulty, but is not actually informed by deep knowledge of the source of the difficulty or the nature of the difficulty. This could be (but is not necessarily) because the instructor lacks those details as a part of their KST. Be on the lookout for decisions that are designed to address a misconception (or lack of |

| | |
| --- | --- |
| | knowledge) that are based on wholesale evaluations of class performance rather than the student thinking of individuals that may or may not be evident in the source material of their evaluations. Other times, instructors may have general ideas about why students hold certain misconceptions, but these are often described as perceptions rather than knowledge based on evidence. Plans to address the misconception with broad-strokes strategies reflects this lack of specificity. For instance, an instructor may recognize that a certain concept/task is difficult for students and decide to cover it more in depth, give students more practice with the task, or spend more time with it during lecture. |
| Lacking evidence of integration | Captures evidence of KIS that lack evidence of a link between the instructional strategy and the instructor’s knowledge of student thinking. Instructors are describing the thinking behind a topic-specific instructional decision but the reasoning for making this decision is vague OR they have clearly made the decision based on something other than knowledge of student thinking. This does NOT include instructional decisions that are logistical or otherwise based on knowledge instructors have about their students that is not topic specific. |

#### Table S4. Pedagogical knowledge of how people learn rubric**.**

We scored each interview (i.e., pre- and post-lesson) and summed the scores across both for each participant. Possible scores range from 2 to 10 and were determined based on the number of generative ideas expressed across the pre- and post-lesson interview, as described below. Scores increased by one point if the participant discussed the importance of *refraining from explaining*. Other possible code combinations existed for knowledge of how people learn, but scores depended only on the presence of the code combinations listed below. See code descriptions in Table S3.

| ICAP alignment | Codes in a single interview | Score |
| --- | --- | --- |
| Active ideas only | **Breaking up lecture** and/or **Peer-to-peer listening** and/or **Struggle makes it stick** | 1 |
| 1 generative idea | **Application and practice** or **To explain is to learn** | 2 |
| 2 generative ideas | **To explain is to learn** and **Application and practice** | 3 |
| | **To explain is to learn** and **Generative work as a mirror** | 3 |
| | **Application and practice** and **Generative work as a mirror** | 3 |
| 3 generative ideas | **To explain is to learn** and **Application and practice** and **Generative work as a mirror** | 4 |
| N/A | **Refraining from explaining** | +1 |

#### Table S5. Pedagogical knowledge of monitoring thinking rubric.

We scored each interview (i.e., pre- and post-lesson) and summed the scores across both interviews for each participant. Possible scores range from 2 to 8 and were determined based on the extent to which a participant aimed to monitor the details of students thinking, as described in the table below. *Text in italics* indicates the codes that aligned with each level of the rubric. Table S3 describes each code.

| | 1: Limited evidence | 2: Some evidence | 3: Convincing evidence | 4: Extensive evidence |
| --- | --- | --- | --- | --- |
| **Planning** (pertains to pre-lesson interview) | | | | |
| Evidence of planning to access student thinking to learn the substance of student thinking | Aims to makes only broad evaluative interpretations of student thinking<br><br>*Only Getting it or not* | Some evidence of aiming to monitor details of student thinking<br><br>*1 Monitoring Detailed Thinking* | Convincing evidence of aiming to monitor details of student thinking<br><br>*2 Monitoring Detailed Thinking* | Extensive evidence of aiming to monitor details of student thinking<br><br>*≥3 Monitoring Detailed Thinking* |
| **Implementing/Reflecting** (pertains to post-lesson interview) | | | | |

| | | | | |
| --- | --- | --- | --- | --- |
| Evidence of accessing student thinking to learn the substance of student thinking | Aims to makes only broad evaluative interpretations of student thinking<br><br>*Only Getting it or not* | Some evidence of aiming to monitor details of student thinking<br><br>*1 Monitoring Detailed Thinking* | Convincing evidence of aiming to monitor details of student thinking<br><br>*2 Monitoring Detailed Thinking* | Extensive evidence of aiming to monitor details of student thinking<br><br>*≥3 Monitoring Detailed Thinking* |

#### Table S6. Pedagogical content knowledge about student thinking rubric.

We scored each interview (i.e., pre- and post-lesson) and summed the scores across interviews for each participant. Possible scores range from 2 to 8 and were determined based on the number of topics about which the instructor expressed ideas grounded in evidence from students, as described in the table below. *Text in italics* indicates the codes that aligned with each level of the rubric. Table S3 describes each code.

| | 1: Limited evidence | 2: Some evidence | 3: Convincing evidence | 4: Extensive evidence |
| --- | --- | --- | --- | --- |
| **Planning** (pertains to pre- lesson interview) | | | | |
| Knowledge evident in anticipation of student’s prior knowledge, misconceptions, difficulties with topic(s) taught in target lesson | Some anticipation of student thinking, but no evidence this knowledge is sourced from students<br><br>*Only KST-Lacking evidence from students* | Some anticipation of student thinking, with minimal evidence that this knowledge is sourced from students<br><br>*KST-Lacking evidence from students and KST-Student validated about 1-2 topic(s)* | Anticipating student thinking about several topics, and sourced from students<br><br>*KST-Student validated about 3-4 topics* | Many instances of anticipating student thinking about different topics, and sourced from students<br><br>*KST-Student validated about ≥5 topics* |
| **Implementing/Reflecting** (pertains to post-lesson interview) | | | | |
| Knowledge evident in recognition of student’s prior knowledge, misconceptions, and difficulties with specific topics during the target lesson | Some discussion of student thinking, but no evidence this knowledge is sourced from students<br><br>*Only KST-Lacking evidence from students* | Some discussion of student thinking, and minimal evidence that this knowledge is sourced from students<br><br>*KST-Lacking evidence from students and KST-Student validated about 1-2 topic(s)* | Several instances of discussing student thinking that is sourced from students<br><br>*KST-Student validated about 3-4 topics* | Many instances of discussing student thinking about different topics, and sourced from students<br><br>*KST- Student validated about ≥5 topics* |

#### Table S7. Pedagogical content knowledge about instructional strategies rubric.

We scored each interview (i.e., pre- and post-lesson) and summed the scores across interviews for each participant. Possible scores range from 2 to 8 and were determined based on the number of topics about which the instructor expressed instructional strategies and the extent which these aligned with their knowledge of student thinking, as described in the table below. *Text in italics* indicates the codes that aligned with each level of the rubric. Table S3 describes each code.

| | 1: Limited evidence | 2: Some evidence | 3: Convincing evidence | 4: Extensive evidence |
| --- | --- | --- | --- | --- |
| **Planning** (pertains to pre- lesson interview) | | | | |
| Knowledge evident in planned instructional strategies and their basis in student thinking about specific topics | Some planned instructional strategies, but no evidence they are designed or selected to account for student thinking<br><br>*Only KIS-Lacking evidence of integration* | Some planned instructional strategies, with minimal accounting of student thinking in design/selection of IS<br><br>*KIS-Broad stroke and/or KIS-Tailored about 1-2 distinct strategies* | Several planned instructional strategies that account for student thinking in design/selection of IS<br><br>*KIS-Broad stroke and/or KIS-Tailored about 3 distinct strategies (maximum = KIS-Tailored about 2 strategies)* | Several planned instructional strategies that tailor to student thinking in design/selection of IS<br><br>*KIS-Tailored about ≥3 strategies* |
| **Implementing/Reflecting** (pertains to post-lesson interview) | | | | |
| Knowledge evident in discussion of how instructional strategies in the target lesson related to student thinking about specific topics | Some discussion of instructional strategies, but no evidence they are designed or selected to account for student thinking<br><br>*Only KIS-Lacking evidence of integration* | Some discussion of instructional strategies, with minimal accounting of student thinking in design/selection of IS<br><br>*KIS-Broad stroke and/or KIS-Tailored about 1-2 distinct strategies* | Several instances of discussing instructional strategies that account for student thinking in design/selection of IS<br><br>*KIS-Broad stroke and/or KIS-Tailored about 3 distinct strategies (maximum = KIS-Tailored about 2 strategies)* | Multiple instances of discussing instructional strategies that tailor to student thinking in design/selection of IS<br><br>*KIS-Tailored about ≥3 strategies* |

Table S8. Modifications made to concept inventories, at which stage, and rationale.

| | |
|---|---|
| **Conceptual Assessment of Natural Selection (CANS)**[1] | |
| Prior to data collection | None removed |
| Based on psychometric analysis of pilot data | None removed |
| Based on psychometric analysis of this dataset | None removed |
| Items used for final data analyses | All items (n = 24)<br>These items address the following concepts: fundamentals of evolution by natural selection, origin of variation, sources of phenotypic variation, role of differential survival/reproduction in selection, basic inheritance. |
| Items used for common question set (i.e., anchor items) | Items 1, 4 |
| **Introductory Molecular and Cellular Biology** Assessment **(IMCA)**[2] | |
| Prior to data collection | Items 2, 3, 4, 5, 6, 7, 8 removed because they assessed factual recall |
| Based on psychometric analysis of pilot data | Item 21 removed due to negative factor loading in prior pilot work, which means student who answered it correctly performed worse on the instrument than did students who answered it correctly |
| Based on psychometric analysis of this dataset | Item 15 due to low discrimination and high difficulty |
| Items used for final data analyses (numbering based on the published instrument in Shi et al., 2010). | Item 1, 9, 10, 11, 12, 13, 14, 16, 17, 18, 19, 20, 22, 23, 24 (n = 15 items)<br><br>These items address the following concepts: origin of variation, hydrophobic effect, thermodynamics and kinetics, photosynthesis and cellular respiration, DNA replication, gene expression |
| Items used for common question set (i.e., anchor items) | 13, 14, 19, 23 |
| **Genetics Concept Assessment (GCA)**[3] | |
| Prior to data collection | No items removed |
| Based on pilot data | No items removed |
| Based on psychometric analysis of this dataset | Items 3, 10, 12, 13, 15, 17, 18, 19, 22, 23, 24 due to negative discrimination and/or extreme difficulty (poor functioning) |
| Items used for final data analyses | None. Due to the high number of poorly functioning items, GCA data were excluded from final analyses. |

| | |
|---|---|
| Items used for common question set (i.e., anchor items) | None. Due to the high number of poorly functioning items, GCA data were excluded from final analyses. |

[1]Kalinowski, S. T., Leonard, M. J., & Taper, M. L. (2016). Development and validation of the conceptual assessment of natural selection (CANS). *CBE—Life Sciences Education*, *15*(4), ar64.

[2]Shi, J., Wood, W. B., Martin, J. M., Guild, N. A., Vicens, Q., & Knight, J. K. (2010). A diagnostic assessment for introductory molecular and cell biology. *CBE—Life Sciences Education*, *9*(4), 453-461.

[3]Smith, M. K., & Knight, J. K. (2012). Using the Genetics Concept Assessment to document persistent conceptual difficulties in undergraduate genetics courses. *Genetics*, *191*(1), 21-32.

#### Table S9. Results of statistical tests of the relationships between teaching knowledge and instructors’ prior experiences (n = 57).

We used t-tests and non-parametric tests to compare teaching knowledge scores and teaching professional development (PD) experiences. DBER = discipline-based education research; PK = pedagogical knowledge; PCK = pedagogical content knowledge. * $p <0.05$

| | PK about how people learn | PK about monitoring thinking | PCK about student thinking | PCK about instructional strategies |
|---|---|---|---|---|
| Terms of college biology teaching experience | r=-0.14,p=.29 | r=0.04, p=.74 | r=0.18,p=.18 | r=-0.19,p=.16 |
| % of position formally dedicated to teaching | r=0.04,p=.75 | r=-0.25, p = .06 | r=-0.12,p=.37 | r=0.02, p=.88 |
| 40+ hours of PD | W[1]=110, p=.51 | W=88, p=.79 | W=91, p=.88 | T=-0.74, p=.48 |
| Led PD | W=101, p=.15 | W=80.5, p=.03* | W=176, p=.25 | T=1.35, p=.19 |
| Formal grad training | W=113, p=.31 | W=165, p=.45 | W=142, p=1 | T=-2.68, p=.01* |
| Published DBER | W=66, p=.12 | W=71, p=.17 | W=122, p=.48 | T=1.30, p=.22 |

[1]When the assumption of normality was not met, we used Wilcoxson rank sum test. Otherwise, we used Welch’s 2-sample t-test.

#### Table S10. Correlations among types of teaching knowledge (n = 57).

This table includes Pearson’s product-moment correlations (r), 95% confidence intervals, and p-values indicating the probability that this value or one that is more extreme would be found by chance alone. PK = pedagogical knowledge; PCK = pedagogical content knowledge. * $p <0.05$, **$p < 0.01$

| | PK about how people learn | PK about monitoring thinking | PCK about student thinking | PCK about instructional strategies |
|---|---|---|---|---|
| PK about how people learn | | r = 0.39, (0.14, 0.59), p = .003** | r = 0.30, (0.04, 0.52), p = .02* | r = 0.28, (0.02, 0.50), p = .03* |
| PK about monitoring thinking | | | r = 0.04 (-0.22, 0.30), p = .75 | r = -0.11 (-0.36, 0.15), p = .39 |
| PCK about student thinking | | | | r = 0.59, (0.39, 0.74), p < .00001** |
| PCK about instructional strategies | | | | |

Table S11. Descriptive statistics of learning gains, measured as normalized gains per course.

| | Mean | Median | SD | N | Min | Max |
|---|---|---|---|---|---|---|
| All courses | 0.14 | 0.15 | 0.10 | 34 | -0.02 | 0.34 |
| CANS | 0.15 | 0.15 | 0.10 | 21 | -0.03 | 0.34 |
| IMCA | 0.12 | 0.16 | 0.10 | 13 | -0.03 | 0.30 |

Table S12. Regression output for hierarchical models examining the relationship between **PK about how people learn** and normalized learning gains, with and without instructional practices as a mediating variable.

Since the relationship between teaching knowledge and student learning was statistically significant, we conducted mediation analysis to determine if class time dedicated to generative work opportunities could explain this relationship. Output for mediation analysis has two level two models because it examines direct and indirect relationships between teaching knowledge and student learning * $p < 0.05$, ** $p < 0.01$

| Variable (reference level) | Estimate | 95% LB | 95% UB | P-value |
|---|---|---|---|---|
| Model WITHOUT instructional practices as mediating variable | | | | |
| Level 1 model: Normalized gains ~ Generation status + Gender + High School GPA + Race/Ethnicity ($R^2 = 0.009$, N = 34 courses; N = 2,586 students) | | | | |
| Generation status (First gen) | 0.004 | -0.029 | 0.037 | .819 |
| Gender (Male) | 0.040 | 0.009 | 0.071 | .012* |
| High School GPA | 0.009 | -0.032 | 0.050 | .654 |
| Black/African American[1] | -0.039 | -0.092 | 0.014 | .148 |
| Asian Group 1[2] | -0.016 | -0.073 | 0.041 | .579 |
| Asian Group 2[3] | -0.019 | -0.062 | 0.024 | .385 |
| Latiné[4] | -0.038 | -0.081 | 0.005 | .079 |
| Indigenous American | 0.004 | -0.098 | 0.106 | .938 |
| Middle Eastern | -0.073 | -0.138 | -0.008 | .028* |
| Other racial groups[5] | -0.138 | -0.222 | -0.054 | .001** |
| Residual variance[6] | | | | |
| Null model | 0.129 | 0.121 | 0.137 | .000** |
| With predictors | 0.129 | 0.121 | 0.137 | .000** |
| Level 2 model: Normalized gains ~ Knowledge score + Time on topic + Class Size + Semester of data collection ($R^2 = 0.291$, N = 34 courses; N = 2,586 students; after adding knowledge score, change in $R^2 = +0.151$) | | | | |
| Knowledge score | 0.021 | 0.003 | 0.039 | .020* |
| Time on topic | 0.000 | 0.000 | 0.000 | .213 |

| | | | | |
|---|---|---|---|---|
| Class Size | 0.000 | 0.000 | 0.000 | .674 |
| Data collection semester 2 | -0.016 | -0.167 | 0.135 | .837 |
| Data collection semester 3 | -0.074 | -0.223 | 0.075 | .329 |
| Data collection semester 4 | -0.111 | -0.272 | 0.050 | .177 |
| Data collection semester 5 | -0.042 | -0.197 | 0.113 | .591 |
| Residual Variance | | | | |
| Null model | 0.008 | 0.004 | 0.012 | .001** |
| With predictors | 0.005 | 0.001 | 0.009 | .003** |
| Model WITH instructional practices as mediating variable | | | | |
| Level 1 model: Normalized gains ~ Generation status + Gender + High School GPA + Race/Ethnicity ($R^2$ = 0.009, N = 33 courses; N = 2,455) | | | | |
| Generation status (First gen) | 0.009 | -0.026 | 0.044 | .600 |
| Gender (Male) | 0.045 | 0.014 | 0.076 | .006** |
| High School GPA | 0.009 | -0.034 | 0.052 | .671 |
| Black/African American1 | -0.032 | -0.087 | 0.023 | .244 |
| Asian Group 12 | -0.011 | -0.070 | 0.048 | .700 |
| Asian Group 23 | -0.019 | -0.064 | 0.026 | .411 |
| Latiné4 | -0.043 | -0.088 | 0.002 | .058 |
| Indigenous American | -0.008 | -0.112 | 0.096 | .876 |
| Middle Eastern | -0.070 | -0.137 | -0.003 | .037* |
| Other racial groups5 | -0.126 | -0.212 | -0.040 | .004** |
| Residual variance[6] | 0.130 | 0.122 | 0.138 | .000*** |
| Level 2 model: Normalized gains ~ Instructional practice + Knowledge score + Time on topic + Class Size + Semester of data collection ($R^2$ = 0.357, N = 33 courses; N = 2,455; after adding generative work time and knowledge score, change in $R^2$ = +0.217) | | | | |
| Proportion of class time dedicated to generative work | 0.046 | -0.326 | 0.418 | .807 |
| Knowledge score | 0.022 | 0.004 | 0.040 | .021* |
| Time on topic | 0.000 | 0.000 | 0.000 | .114 |
| Class Size | 0.000 | 0.000 | 0.000 | .526 |
| Data collection semester 2 | -0.018 | -0.165 | 0.129 | .814 |
| Data collection semester 3 | -0.098 | -0.247 | 0.051 | .195 |
| Data collection semester 4 | -0.118 | -0.277 | 0.041 | .146 |
| Data collection semester 5 | -0.054 | -0.205 | 0.097 | .483 |
| Level 2 mediation model: Instructional practices ~ Knowledge score ($R^2$ = 0.156, N = 33 courses; N = 2,455) | | | | |
| Knowledge score | 0.018 | 0.004 | 0.032 | .013* |
| Residual variance[6] | | | | |
| Generative work | 0.007 | 0.003 | 0.011 | .000*** |
| Normalized gains | 0.005 | 0.001 | 0.009 | .005** |

[1]For racial/ethnic group, the reference group is students who identified as White.

[2]Asian Group 1 includes students who identified as: Vietnamese, Filipinx, Pacific Islander, Taiwanese, Hmong, Indonesian, Cambodian, Laotian, Thai, Burmese, [3]Pakistani, Nepal, Sri Lankan, Bangladeshi, Bengali, Mongolian

Asian Group 2 includes students who identified as: Chinese, Indian, Japanese, and Korean

[4]Latiné includes students who identified as: Central American, Chicanx/Mexican, South American

[5]Other racial groups includes students who self-described the following racial/ethnic identities: Jewish, Slavic, Armenian, Mediterranean, Ambiguous Asian, Singaporian, and those who declined to state a racial/ethnic identity

[6]Residual variance is unexplained variance in gain scores. At Level 1, it represents individual level unexplained variance. At Level 2, it represents classroom level unexplained variance (i.e., random intercept residual variance component).

Table S13. Regression output for hierarchical models examining the relationship between **PK about monitoring thinking** and normalized learning gains.

N = 34 courses; N = 2,586 students.

| Variable (reference level) | Estimate | 95% LB | 95% UB | P-value |
| --- | --- | --- | --- | --- |
| Level 1 model: Normalized gains ~ Generation status + Gender + High School GPA + Race/Ethnicity ($R^2$ = 0.009) | | | | |
| Generation status (First gen) | 0.004 | -0.031 | 0.039 | .833 |
| Gender (Male) | 0.040 | 0.009 | 0.071 | .014* |
| High School GPA | 0.009 | -0.032 | 0.050 | .656 |
| Black/African American[1] | -0.039 | -0.092 | 0.014 | .145 |
| Asian Group 1[2] | -0.018 | -0.075 | 0.039 | .544 |
| Asian Group 2[3] | -0.019 | -0.062 | 0.024 | .383 |
| Latiné[4] | -0.039 | -0.082 | 0.004 | .073 |
| Indigenous American | 0.004 | -0.098 | 0.106 | .941 |
| Middle Eastern | -0.074 | -0.139 | -0.009 | .026* |
| Other racial groups[5] | -0.139 | -0.223 | -0.055 | .001** |
| Residual variance[6] | 0.129 | 0.125 | 0.133 | .000*** |
| Level 2 model: Normalized gains ~ Knowledge score + Time on topic + Class Size + Semester of data collection ($R^2$ =0 .163; after adding knowledge score, change in $R^2$ = +0.023) | | | | |
| Knowledge score | 0.011 | -0.016 | 0.038 | .415 |
| Time on topic | 0.000 | 0.000 | 0.000 | .225 |
| Class Size | 0.000 | 0.000 | 0.000 | .949 |
| Data collection semester 2 | -0.083 | -0.230 | 0.064 | .269 |
| Data collection semester 3 | -0.120 | -0.273 | 0.033 | .122 |
| Data collection semester 4 | -0.117 | -0.289 | 0.055 | .181 |
| Residual variance[6] | | | | |
| Normalized gains | 0.006 | 0.002 | 0.010 | .002** |

[1]For racial/ethnic group, the reference group is students who identified as White.

[2]Asian Group 1 includes students who identified as: Vietnamese, Filipinx, Pacific Islander, Taiwanese, Hmong, Indonesian, Cambodian, Laotian, Thai, Burmese, [3]Pakistani, Nepal, Sri Lankan, Bangladeshi, Bengali, Mongolian

Asian Group 2 includes students who identified as: Chinese, Indian, Japanese, and Korean

[4]Latiné includes students who identified as: Central American, Chicanx/Mexican, South American

[5]Other racial groups includes students who self-described the following racial/ethnic identities: Jewish, Slavic, Armenian, Mediterranean, Ambiguous Asian, Singaporian, and those who declined to state a racial/ethnic identity

[6]Residual variance is unexplained variance in gain scores. At Level 1, it represents individual level unexplained variance. At Level 2, it represents classroom level unexplained variance (i.e., random intercept residual variance component).

Table S14. Regression output for hierarchical models examining the relationship between **PCK about student thinking** and normalized learning gains.

N = 34 courses; N = 2,586 students.

| Variable (reference level) | Estimate | 95% LB | 95% UB | P-value |
| --- | --- | --- | --- | --- |

| | | | | |
|---|---|---|---|---|
| Level 1 model: Normalized gains ~ Generation status + Gender + High School GPA + Race/Ethnicity ($R^2$ = 0.009) | | | | |
| Generation status (First gen) | 0.004 | -0.031 | 0.039 | .823 |
| Gender (Male) | 0.040 | 0.009 | 0.071 | .013* |
| High School GPA | 0.009 | -0.032 | 0.050 | .668 |
| Black/African American[1] | -0.039 | -0.092 | 0.014 | .145 |
| Asian Group 1[2] | -0.018 | -0.075 | 0.039 | .535 |
| Asian Group 2[3] | -0.020 | -0.063 | 0.023 | .379 |
| Latiné[4] | -0.039 | -0.082 | 0.004 | .076 |
| Indigenous American | 0.004 | -0.098 | 0.106 | .941 |
| Middle Eastern | -0.074 | -0.139 | -0.009 | .026* |
| Other racial groups[5] | -0.139 | -0.223 | -0.055 | .001** |
| Residual variance[6] | 0.129 | 0.121 | 0.137 | .000*** |
| Level 2 model: Normalized gains ~ Knowledge score + Time on topic + Class Size + Semester of data collection ($R^2$ = 0.140; after adding knowledge score, change in $R^2$ = +0.000) | | | | |
| Knowledge score | 0.000 | -0.022 | 0.022 | .980 |
| Time on topic | 0.000 | 0.000 | 0.000 | .112 |
| Class Size | 0.000 | 0.000 | 0.000 | .768 |
| Data collection semester 2 | -0.089 | -0.238 | 0.060 | .241 |
| Data collection semester 3 | -0.127 | -0.284 | 0.030 | .113 |
| Data collection semester 4 | -0.114 | -0.286 | 0.058 | .198 |
| Data collection semester 5 | -0.108 | -0.269 | 0.053 | .186 |
| Residual variance[6] | 0.007 | 0.003 | 0.011 | .002** |

[1]For racial/ethnic group, the reference group is students who identified as White.

[2]Asian Group 1 includes students who identified as: Vietnamese, Filipinx, Pacific Islander, Taiwanese, Hmong, Indonesian, Cambodian, Laotian, Thai, Burmese, [3]Pakistani, Nepal, Sri Lankan, Bangladeshi, Bengali, Mongolian

Asian Group 2 includes students who identified as: Chinese, Indian, Japanese, and Korean

[4]Latiné includes students who identified as: Central American, Chicanx/Mexican, South American

[5]Other racial groups includes students who self-described the following racial/ethnic identities: Jewish, Slavic, Armenian, Mediterranean, Ambiguous Asian, Singaporian, and those who declined to state a racial/ethnic identity

[6]Residual variance is unexplained variance in gain scores. At Level 1, it represents individual level unexplained variance. At Level 2, it represents classroom level unexplained variance (i.e., random intercept residual variance component).

Table S15. Regression output for hierarchical models examining the relationship between **PCK about instructional strategies** and normalized learning gains.

N = 34 courses; N = 2,586 students.

| Variable (reference level) | Estimate | 95% LB | 95% UB | P-value |
|---|---|---|---|---|
| Level 1 model: Normalized gains ~ Generation status + Gender + High School GPA + Race/Ethnicity ($R^2$ = 0.009) | | | | |
| Generation status (First gen) | 0.004 | -0.031 | 0.039 | .832 |
| Gender (Male) | 0.040 | 0.009 | 0.071 | .013* |
| High School GPA | 0.009 | -0.032 | 0.050 | .669 |
| Black/African American[1] | -0.039 | -0.092 | 0.014 | .145 |
| Asian Group 1[2] | -0.018 | -0.075 | 0.039 | .535 |
| Asian Group 2[3] | -0.020 | -0.063 | 0.023 | .379 |
| Latiné[4] | -0.039 | -0.082 | 0.004 | .077 |
| Indigenous American | 0.004 | -0.098 | 0.106 | .941 |
| Middle Eastern | -0.074 | -0.139 | -0.009 | .026* |
| Other racial groups[5] | -0.139 | -0.223 | -0.055 | .001** |

| | | | | |
|---|---|---|---|---|
| Residual variance[6] | 0.129 | 0.121 | 0.137 | .000*** |
| Level 2 model: Normalized gains ~ Knowledge score + Time on topic + Class Size + Semester of data collection ($R^2$ = 0.148; after adding knowledge score, change in $R^2$ = +0.008) | | | | |
| Knowledge score | 0.006 | -0.023 | 0.035 | .669 |
| Time on topic | 0.000 | 0.000 | 0.000 | .098 |
| Class Size | 0.000 | 0.000 | 0.000 | .689 |
| Data collection semester 2 | -0.090 | -0.237 | 0.057 | .230 |
| Data collection semester 3 | -0.128 | -0.281 | 0.025 | .097 |
| Data collection semester 4 | -0.113 | -0.285 | 0.059 | .200 |
| Data collection semester 5 | -0.104 | -0.259 | 0.051 | .191 |
| Residual variance[6] | 0.007 | .003 | .011 | .003** |

[1]For racial/ethnic group, the reference group is students who identified as White.
[2]Asian Group 1 includes students who identified as: Vietnamese, Filipinx, Pacific Islander, Taiwanese, Hmong, Indonesian, Cambodian, Laotian, Thai, Burmese, [3]Pakistani, Nepal, Sri Lankan, Bangladeshi, Bengali, Mongolian
Asian Group 2 includes students who identified as: Chinese, Indian, Japanese, and Korean
[4]Latiné includes students who identified as: Central American, Chicanx/Mexican, South American
[5]Other racial groups includes students who self-described the following racial/ethnic identities: Jewish, Slavic, Armenian, Mediterranean, Ambiguous Asian, Singaporian, and those who declined to state a racial/ethnic identity
[6]Residual variance is unexplained variance in gain scores. At Level 1, it represents individual level unexplained variance. At Level 2, it represents classroom level unexplained variance (i.e., random intercept residual variance component).

Table S16. Regression output for hierarchical models examining the relationship between **generative active learning** and normalized learning gains.

N = 33 courses; N = 2,455 students.

| Variable (reference level) | Estimate | 95% LB | 95% UB | P-value |
|---|---|---|---|---|
| Level 1 model: Normalized gains ~ Generation status + Gender + High School GPA + Race/Ethnicity ($R^2$ = 0.009) | | | | |
| Generation status (First gen) | 0.010 | -0.025 | 0.045 | .599 |
| Gender (Male) | 0.045 | 0.014 | 0.076 | .007** |
| High School GPA | 0.009 | -0.034 | 0.052 | .678 |
| Black/African American[1] | -0.033 | -0.088 | 0.022 | .238 |
| Asian Group 1[2] | -0.013 | -0.072 | 0.046 | .655 |
| Asian Group 2[3] | -0.019 | -0.064 | 0.026 | .403 |
| Latiné[4] | -0.043 | -0.088 | 0.002 | .060 |
| Indigenous American | -0.008 | -0.112 | 0.096 | .874 |
| Middle Eastern | -0.071 | -0.138 | -0.004 | .036* |
| Other racial groups[5] | -0.127 | -0.213 | -0.041 | .004** |
| Residual variance[6] | 0.130 | 0.122 | 0.138 | .000*** |
| Level 2 model: Normalized gains ~ Active learning time+ Time on topic + Class Size + Semester of data collection ($R^2$ = 0.211; after adding generative work time, change in $R^2$ = +0.071) | | | | |
| Generative work time | 0.200 | -0.356 | 0.396 | .298 |
| Time on topic | 0.000 | 0.000 | 0.000 | .107 |
| Class Size | 0.000 | 0.000 | 0.000 | .992 |
| Data collection semester 2 | -0.089 | -0.234 | 0.056 | .231 |
| Data collection semester 3 | -0.141 | -0.298 | 0.016 | .076 |
| Data collection semester 4 | -0.128 | -0.299 | 0.043 | .144 |
| Data collection semester 5 | -0.118 | -0.271 | 0.035 | .131 |

| | | | | |
|---|---|---|---|---|
| Residual variance[6] | 0.006 | 0.002 | 0.010 | .003** |

[1]For racial/ethnic group, the reference group is students who identified as White.

[2]Asian Group 1 includes students who identified as: Vietnamese, Filipinx, Pacific Islander, Taiwanese, Hmong, Indonesian, Cambodian, Laotian, Thai, Burmese, [3]Pakistani, Nepal, Sri Lankan, Bangladeshi, Bengali, Mongolian

Asian Group 2 includes students who identified as: Chinese, Indian, Japanese, and Korean

[4]Latiné includes students who identified as: Central American, Chicanx/Mexican, South American

[5]Other racial groups includes students who self-described the following racial/ethnic identities: Jewish, Slavic, Armenian, Mediterranean, Ambiguous Asian, Singaporian, and those who declined to state a racial/ethnic identity

[6]Residual variance is unexplained variance in gain scores. At Level 1, it represents individual level unexplained variance. At Level 2, it represents classroom level unexplained variance (i.e., random intercept residual variance component).

Table S17. Regression output for hierarchical models examining the relationship between **all active learning** and normalized learning gains.

N = 33 courses; N = 2,455 students. For racial/ethnic group, the reference group is students who identified as white.

| Variable (reference level) | Estimate | 95% LB | 95% UB | P-value |
|---|---|---|---|---|
| Level 1 model: Normalized gains ~ Generation status + Gender + High School GPA + Race/Ethnicity ($R^2$ = 0.009) | | | | |
| Generation status (First gen) | 0.009 | -0.026 | 0.044 | .603 |
| Gender (Male) | 0.045 | 0.014 | 0.076 | .006** |
| High School GPA | 0.009 | -0.034 | 0.052 | .679 |
| Black/African American[1] | -0.033 | -0.088 | 0.022 | .239 |
| Asian Group 1[2] | -0.013 | -0.072 | 0.046 | .653 |
| Asian Group 2[3] | -0.019 | -0.064 | 0.026 | .409 |
| Latiné[4] | -0.043 | -0.088 | 0.002 | .060 |
| Indigenous American | -0.009 | -0.113 | 0.095 | .871 |
| Middle Eastern | -0.071 | -0.138 | -0.004 | .036* |
| Other racial groups[5] | -0.127 | -0.213 | -0.041 | .004** |
| Residual variance[6] | 0.130 | 0.122 | 0.138 | .004** |
| Level 2 model: Normalized gains ~ Active learning time + Time on topic + Class Size + Semester of data collection ($R^2$ = 0.188; after adding active + generative work time, change in $R^2$ = +0.048) | | | | |
| Active + generative work time | 0.087 | -0.189 | 0.363 | .535 |
| Time on topic | 0.000 | 0.000 | 0.000 | 0.225 |
| Class Size | 0.000 | 0.000 | 0.000 | 0.949 |
| Data collection semester 2 | -0.100 | -0.247 | 0.047 | .183 |
| Data collection semester 3 | -0.152 | -0.309 | 0.048 | .058 |
| Data collection semester 4 | -0.129 | -0.305 | 0.047 | .151 |
| Data collection semester 5 | -0.125 | -0.280 | 0.030 | .115 |
| Residual variance[6] | 0.006 | 0.002 | 0.010 | .003** |

[1]For racial/ethnic group, the reference group is students who identified as White.

[2]Asian Group 1 includes students who identified as: Vietnamese, Filipinx, Pacific Islander, Taiwanese, Hmong, Indonesian, Cambodian, Laotian, Thai, Burmese, [3]Pakistani, Nepal, Sri Lankan, Bangladeshi, Bengali, Mongolian

Asian Group 2 includes students who identified as: Chinese, Indian, Japanese, and Korean

[4]Latiné includes students who identified as: Central American, Chicanx/Mexican, South American

[5]Other racial groups includes students who self-described the following racial/ethnic identities: Jewish, Slavic, Armenian, Mediterranean, Ambiguous Asian, Singaporian, and those who declined to state a racial/ethnic identity

[6]Residual variance is unexplained variance in gain scores. At Level 1, it represents individual level unexplained variance. At Level 2, it represents classroom level unexplained variance (i.e., random intercept residual variance component).
